# CLAP-BAQ27: A leakage controlled benchmark set for fair performance assessment of affinity prediction models

**DOI:** 10.64898/2026.12.23.776157

**Authors:** Maarten van Damme, Brook Wander, Matthew Noyes, Phyo Phyo Zin, Richard Hong, Julian Alverio, Punit K. Jha, Kevin Ryczko, Martin Ganahl

**Author notes:** Corresponding authors Correspondence: {, }. Cofirst authors (Maarten van Damme, Brook Wander).

## Abstract

Estimation of binding affinity for protein-ligand systems is considered a potential key enabler for early-stage drug discovery and development. Fueled by the successes of deep learning for structure prediction, the field is experiencing a surge of research activities and model publications. Despite the hype, real-world performances of many models routinely fall short of those reported on various public and private benchmarks. The lack of published training data makes fair comparisons between models challenging, and information leakage from training to test sets is hypothesized to be a major driver of performance. A confounding factor is the lack of a community adopted high-quality data set with rigorous train-test splits that would enable fair comparisons and allow progress towards more powerful model architectures. In this work, we curate and publish a high-quality data set for training sequence-based affinity prediction models, and a rigorous training-validation split over the data. We use these splits to train and validate four different models and a molecular weight baseline to make direct architecture comparisons. Our results indicate that structural priors from co-folding do not meaningfully enhance model performance over simple ligand-only or proteochemometric model (PCM) baselines. The data and trained models will be made publicly available.

## Introduction

One of the first steps in many drug discovery and drug development campaigns, once a suitable protein-target has been identified, is the early identification of candidate molecules that bind to the target with decent affinity^1^. Affinity values of promising candidates are then optimized by introducing small, specific modifications to their atomic constituents^2^. In structure-driven drug design campaigns, fast and accurate experimental measurement or computational estimation of molecular binding affinities is a critical requirement for finding and developing novel therapeutics more quickly^3–6^.

Over the past four decades, the pharmaceutical industry has substantially expanded its toolkit for early-stage drug discovery. Modern drug discovery campaigns employ a wide range of approaches: experimental high-throughput screening (HTS)^7,8^, structure-based computational methods such as molecular docking^9^, free energy perturbation (FEP)^10^, and data-driven approaches rooted in cheminformatics and machine learning^11,12^. Machine learning in particular has attracted considerable interest^13,14^, driven in part by landmark advances in protein structure prediction^15–17^ and *de novo* protein design^18,19^. These developments have motivated the exploration of deep learning approaches for binding affinity prediction.

There is a substantial amount of data available for training affinity prediction models. Public repositories such as PubChem^20^ contain hundreds of millions of experimental bioactivity measurements and databases such as ChEMBL^21^ and BindingDB^22^ contain extensive collections of curated bioactivity and binding affinity data. One of the most ambitious plans today is pursued by the OpenBind consortium^23^, which has recently announced to create more than 500,000 publicly available, experimentally validated protein-ligand complex structures and quantitative affinity measurements^24^ over the next five years. Beyond publicly available resources, pharmaceutical companies have substantial proprietary datasets accumulated over decades of HTS and medicinal chemistry campaigns^25^.

This data creates an opportunity to train deep learning models that can improve the accuracy and speed of binding affinity prediction, accelerating compound prioritization and lead optimization in early-stage drug discovery^26^.

Accurately predicting protein-ligand binding affinity is a huge challenge. Binding is a highly complex physical phenomenon governed by intermolecular interactions, solvation effects, and changes in the conformational entropy of the protein, ligand, and surrounding solvent^27,28^. Advances in computational hardware, particularly GPU acceleration, have enabled the use of methods such as FEP for *in silico* computation of binding free energies^10,29^. Despite these advances, approaches still have a substantial computational cost that limits scalability^30,31^, making it impractical to apply them to large-scale virtual screening campaigns.

To address this computational bottleneck, researchers develop machine learning models that predict binding affinity directly from chemical representations of proteins and ligands^32–34^. Because they do not require explicit molecular simulations, these approaches enable rapid affinity estimation at a scale necessary for virtual screening campaigns^35,36^. However, model predictive performance often deteriorates when applied to proteins or ligands that are insufficiently represented in the training datasets^32,37,38^, limiting model usefulness in prospective drug discovery campaigns targeting novel ligands or previously untested proteins.

Recent advances in protein structure prediction offer a potential avenue for addressing these limitations. By integrating structural information learned through co-folding with protein sequence and ligand representations, these new affinity prediction models seek to capture the underlying physics of binding more effectively than conventional approaches^17,39^. Recent literature surrounding models such as Boltz-2^40^ and Nesso-1^41^ heavily emphasize the promise of integrating these structural priors into affinity prediction pipelines, supported by strong performance results on community benchmarks such as CASP16^42^, OpenBind^23^, FEP+^4,43^ or MF-PCBA^44^.

However, while benchmark performances of these models look impressive, results in realistic, practical drug-discovery settings are of mixed success, with some studies confirming their performance^45–50^, some reporting no significant advantages^42,51–55^ and yet others reporting worse performances compared to cheaper, or more traditional methods^39,56–60^. Concerns have been raised that the strong performance results of many models may largely be explained by memorization effects and information leakage between training data sets and different benchmarks^38,56^. Further complicating the situation is the absence of a community-accepted, large-scale benchmark data set that provides rigorously defined training and validation partitions that would enable systematic comparisons between competing approaches^40,56,61^. The purpose of this work is to help addressing this gap.

Here, we present CLAP-BAQ27 (controlled-leakage affinity prediction benchmark - AQ 2027) a carefully curated dataset of protein-ligand activity assays, and provide training and validation splits to allow for rigorous model performance assessment. The splits contain one training and four distinct validation sets treating the bipartite domain applicability of both the protein and the ligand: in-domain, out-of-domain (OOD) w.r.t. ligand, OOD w.r.t. protein, and OOD w.r.t. both. Following the framework proposed by Mattsson and Walters^56^, we adopt Tanimoto similarity on Morgan fingerprints for ligands, and the protein-sequence similarity measure provided by MMseqs2^62^. Our partitioning approach strictly ensures that no OOD ligand has a Tanimoto similarity greater than 0.35 with any training ligand, and no OOD protein has a sequence similarity greater than 0.50 to any protein in the training data.

We use our leakage-controlled evaluation framework to benchmark four different affinity prediction approaches head-to-head: a simple ligand-only baseline (protein representation is learned), a proteochemometric (PCM) model, the Nesso-1 model with a fully retrained affinity prediction head, and a custom affinity prediction model built upon OpenFold3^63^. Our results suggest that structural priors, as they are incorporated in Nesso-1^41^, Boltz-2^40^ or AQAffinity-v2, only provide a minor generalization advantage over the much simpler baselines, while providing basically no performance benefit for in-domain evaluations. This result indicates that current co-folding-based affinity prediction models do not efficiently reason over structural priors, and calls into question their economic benefit over simpler approaches.

## Results and Discussion

### A leakage controlled bipartite split reveals true model generalization

To accurately assess how well protein-ligand binding models generalize to novel targets and chemotypes, benchmarks must control for information leakage. Traditional data-splitting strategies often evaluate on the basis of time^64,65^, or do not adequately evaluate out-of-domain performance^40,41,66^. This can lead to unwanted information leakage from training to validation sets and artificial inflation of model performance due to memorization effects. More recently, the focus has shifted to splitting data on protein sequence similarity or ligand Tanimoto similarity^38,65^. No community consensus has been reached on reasonable thresholds, and practically used values still allow for significant information leakage between training and validation sets. The use of bespoke training and validation splits by research groups, and the lack of a community-adopted rigorous benchmark split, has made it difficult (in some cases next to impossible) to compare different published models next to each other, or draw conclusions about their relative benefits and drawbacks.

To improve this situation, we have curated a large, high-quality dataset of binding affinities and biochemical screening outcomes from public databases, and developed a joint bipartite domain-split optimization pipeline to create leakage-controlled training-validation splits. By applying our novel four part pipeline, we partitioned the curated data into a training set and four validation sets: in-domain (ID), OOD w.r.t. ligand similarity, OOD w.r.t. protein similarity, and OOD w.r.t. to both similarity metrics. Our bipartite splitting strictly enforces threshold constraints on Tanimoto similarity by Morgan fingerprint ≤ 0.35 and sequence similarity ≤ 0.5 between training and different OOD validation sets. Additionally, the splitting procedure naturally results in an ID validation set containing data points which exceed both thresholds simultaneously, see Figure 2, left panel. In the right panel of Figure 2 we show similar density plots for a prototypical chronological split created from ChEMBL and two public benchmarks (CASP16 and OpenBind), all resulting in validation splits with a high degree of similarity to the training data. The OpenBind target EV-A71 2A is a true OOD protein, even though Chembl assay 4260685^67^ in our training data contains the EV-A71 2A protease at ∼98% sequence similarity as part of a poly-protein, but measures activity against the 3C protease of the same poly-protein. The low similarity score is in this case a result of low sequence coverage despite its high sequence identity with the training fragment.

**Figure 1:**
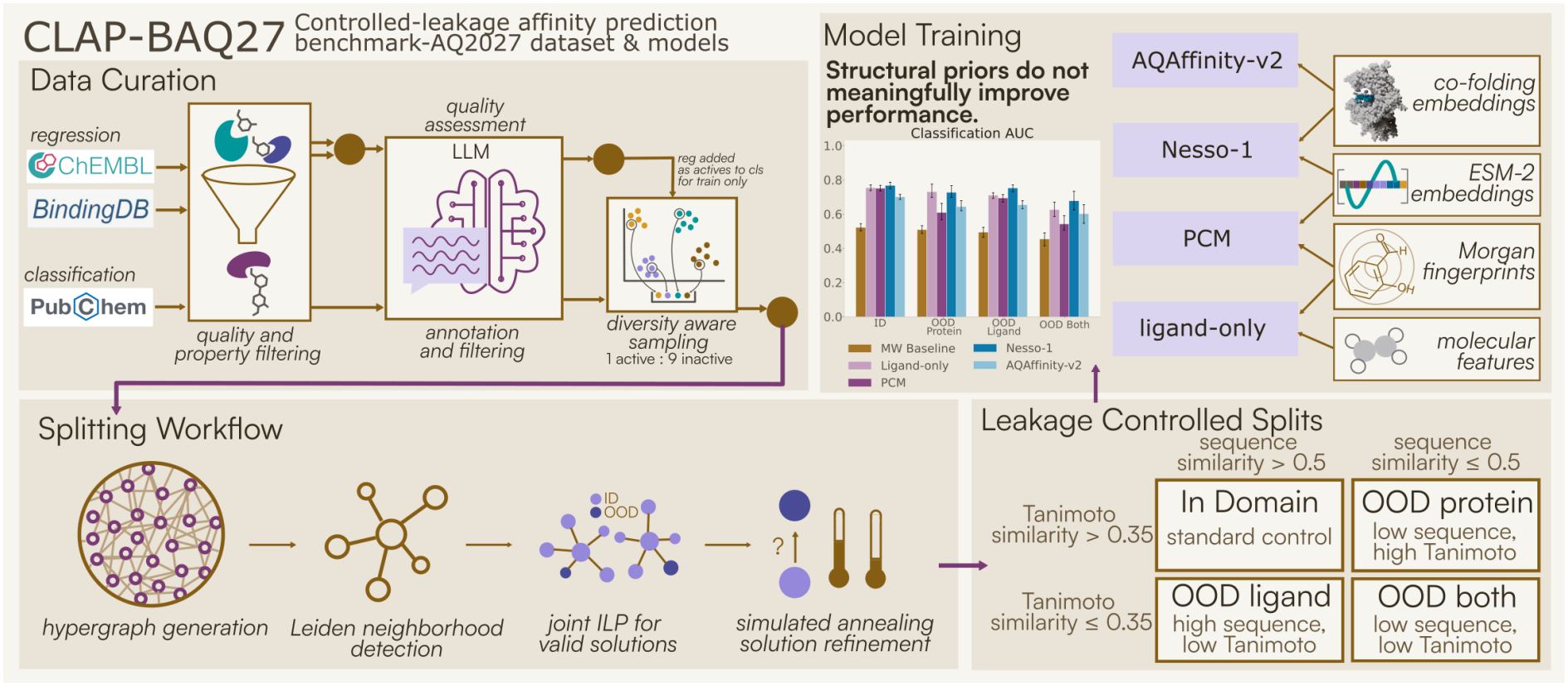
A summary of the work presented here. We curated a leakage controlled data set to make truely direct comparisons between model architectures, which shows that structural priors do not meaningfully improve performance.

**Figure 2:**
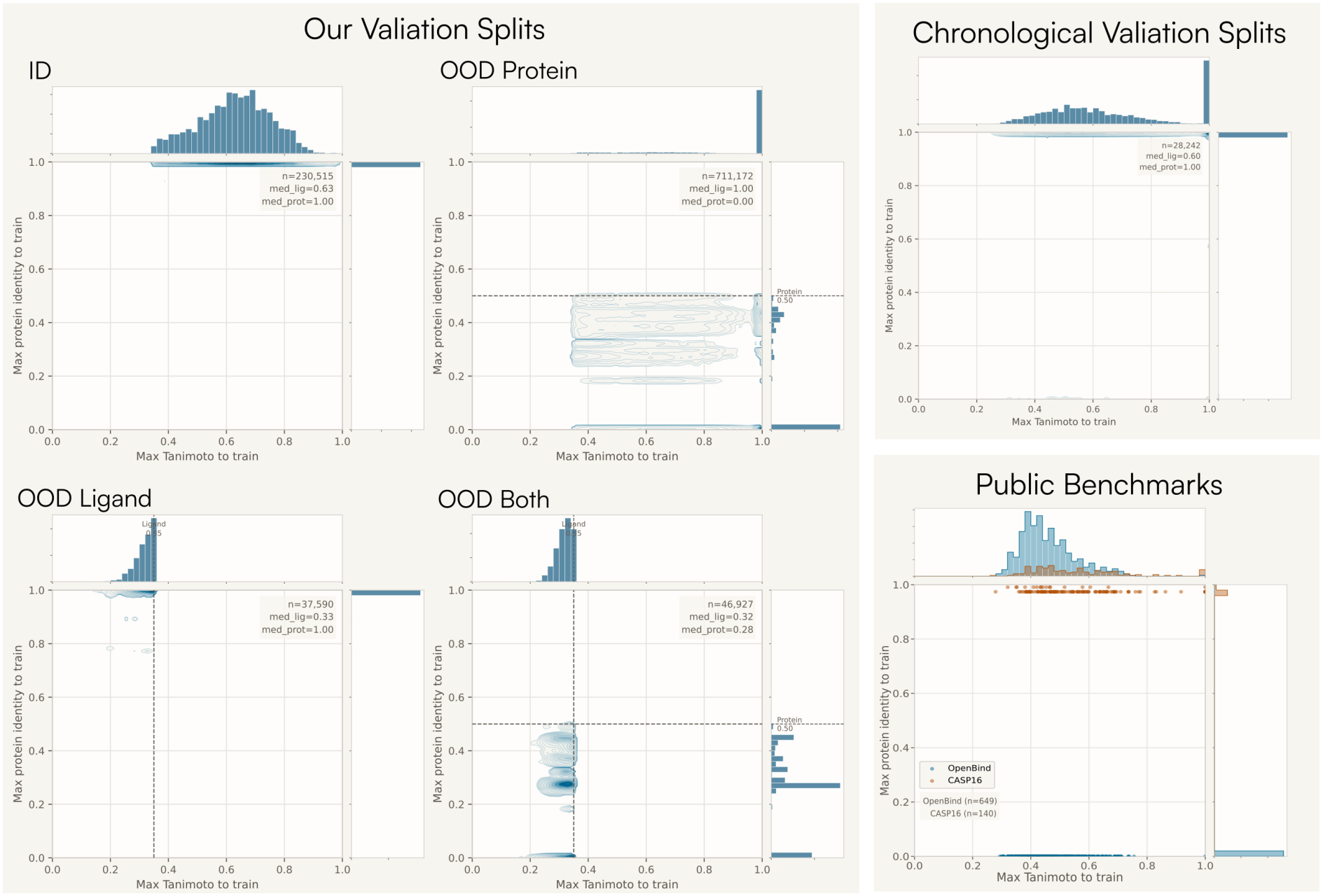
Joint distributions of the maximum ligand (x-axis) and maximum protein similarity (y-axis) for our four validation splits, a prototypical chronological split (top right, taken from ChEMBL with release 37 reserved as validation and all prior releases as train), and two public benchmarks (bottom right), all w.r.t. to our training data. Note that the OpenBind target appears as a fragment of a larger protein in our training data, see also main text.

### Machine learning approaches are currently limited to screening

Our dataset consists of two primary types of data - *regression* data and *classification* data. Both regression and classification data points contain the following main information: an assay-id, the original source, an accession number of the target protein, a protein sequence, a standardized ligand SMILES, and a measurement type, an activity outcome. Furthermore, regression data points have a measurement type value in {IC50, KI, KD}, and a negative log-10 activity value, while classification data points have a measurement type value “classification”, and an activity-outcome value in {Active, Inactive}. Table 1 shows an overview of the column names and their meanings.

**Table 1:** Column names and types of data points in the data set (3,112,380 rows: 1,137,505 regression, 1,974,875 classification). Fill rates give the share of non-null values per dataset.

| # | **Column** | **Type** | **Meaning** |
|---|---|---|---|
| 1 | standardized_smiles | str | Standardized ligand SMILES (ChEMBL structure pipeline) |
| 2 | protein_sequence | str | Uppercased target sequence |
| 3 | measurement_type | str | IC50, KI, KD; classification for classification rows |
| 4 | dataset | str | regression or classification |
| 5 | activity_outcome | str | Active / Inactive (classification label) |
| 6 | assay_id | str | Assay after splitting: source assay, accession, document, type |
| 7 | accession | str | UniProt accession of the target |
| 8 | pactivity | float | − log<sub>10</sub>(molar affinity) |
| 9 | doi | str | DOI of the source document |
| 10 | pubmed_id | int | PubMed ID of the source document |
| 11 | year | int | Publication year |
| 12 | source | str | ChEMBL, BindingDB, PubChem, or a comma-joined combination |

We use this data to train and evaluate four different ML models for affinity prediction: a ligand-only baseline, a PCM model, the Nesso-1 model with freshly trained activity and affinity heads, and a new version of AQAffinity. Each model has a single regression head (trained jointly on all regression data points) and a single classification head (trained on the classification data). We evaluate the model heads on the following metrics: an assay-size weighted mean Spearman rank correlation (denoted as Spearman correlation for brevity) between predicted and experimental values for *K*_*i*_/*K*_*d*_ and IC50, the global (over all assays) Spearman correlation on *K*_*i*_/*K*_*d*_ values, and the area-under-the-curve (AUC) of hit-enrichment, as well as early enrichment at 5% threshold (see Appendix). Figure 3 shows performance comparisons between the different models on these metrics. Our results indicate that there is no substantial difference in performance between simple models (purple) and structure based models (blue) for either regression or classification tasks. Note that for this evaluation, for each model we selected the two best-performing training checkpoints on the ID validation sets w.r.t. a) the assay size weighted mean Spearman correlation averaged for IC50 and *K*_*i*_/*K*_*d*_ assays and b) the AUC for hit-identification, respectively. Both per-assay IC50 as well as per-assay *K*_*i*_/*K*_*d*_ ranking performance of all models is poor, with performances marginally decreasing with increasing hardness of the validation sets. Global *K*_*i*_/*K*_*d*_ ranking performance reaches levels ∼ 0.6 for the ID dataset, but drops again significantly for harder validation sets. Overall, we obtain no evidence of generalization of models to systems far away from their training data. For comparison we also show a simple molecular weight ranking.

**Figure 3:**
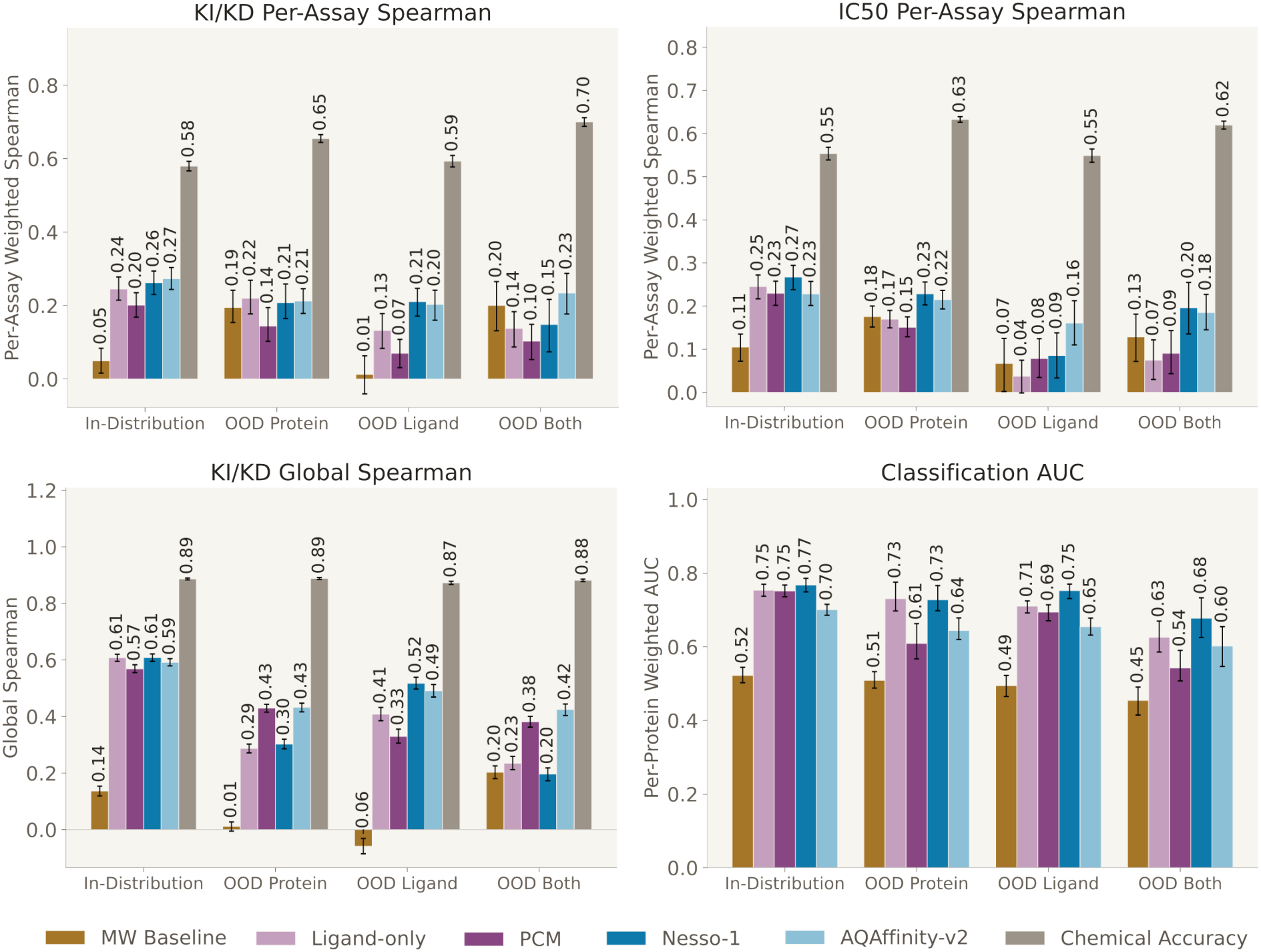
Key performance metrics evaluated across models. AUC uses the classification heads, all others use the applicable regression heads. The bootstrapped 95% confidence intervals are shown as error bars for the bar charts.

Inevitable experimental measurement noise will limit the achievable performance of predictive models trained on it^68^. Using repeated measurements of identical systems, we obtained an estimate of the measurement error: ≈ 0.8 log-10 units for *K*_*i*_/*K*_*d*_ values in our data set. This is slightly above the chemical accuracy threshold of ≈ 0.73. To contextualize the results of the trained models, we show performance of a Gaussian prediction with spread of 0.73 around the experimentally measured value as gray bars in Figure 3 (with label Chemical Accuracy). Results are consistent with reported literature values^68^.

For classification we show the area under the curve (AUC) in Figure 3, which for random selection would be 0.5. Both the simple (purple) and structure-based (blue) models are able to achieve relatively good performance across the validation splits for this task. This performance gives an enrichment factor at 5% (EF@5%) around 4 for ID, but just above 1 for OOD both (see Figure 10 for EF@5%). The primary application of these model should therefore be hit-finding. To be useful for this task, speed is of primary importance, so simpler models provide more utility.

### Over-training and generalization

A commonly observed phenomenon across different models is that different metrics for different modalities peak at different points during training. Generally, OOD metrics peak relatively early, suggesting models are picking up on very simple features. ID performance continues to climb as training proceeds, while generalization starts to decline. As an example, in Figure 4 you can see the validation metrics during training of AQAffinity-v2 and Nesso-1. Please note this figure shows a shorter training time than we used in practice for better interpretability. Because conventional benchmarks still significantly reward memorization over generalization, this is the regime that most publicly available models will be tuned for. It also means that the results are somewhat arbitrary. For example, we can obtain checkpoints with a Spearman correlation anywhere between 0.4 and 0.7 on CASP16 for AQAffinity-v2.

**Figure 4:**
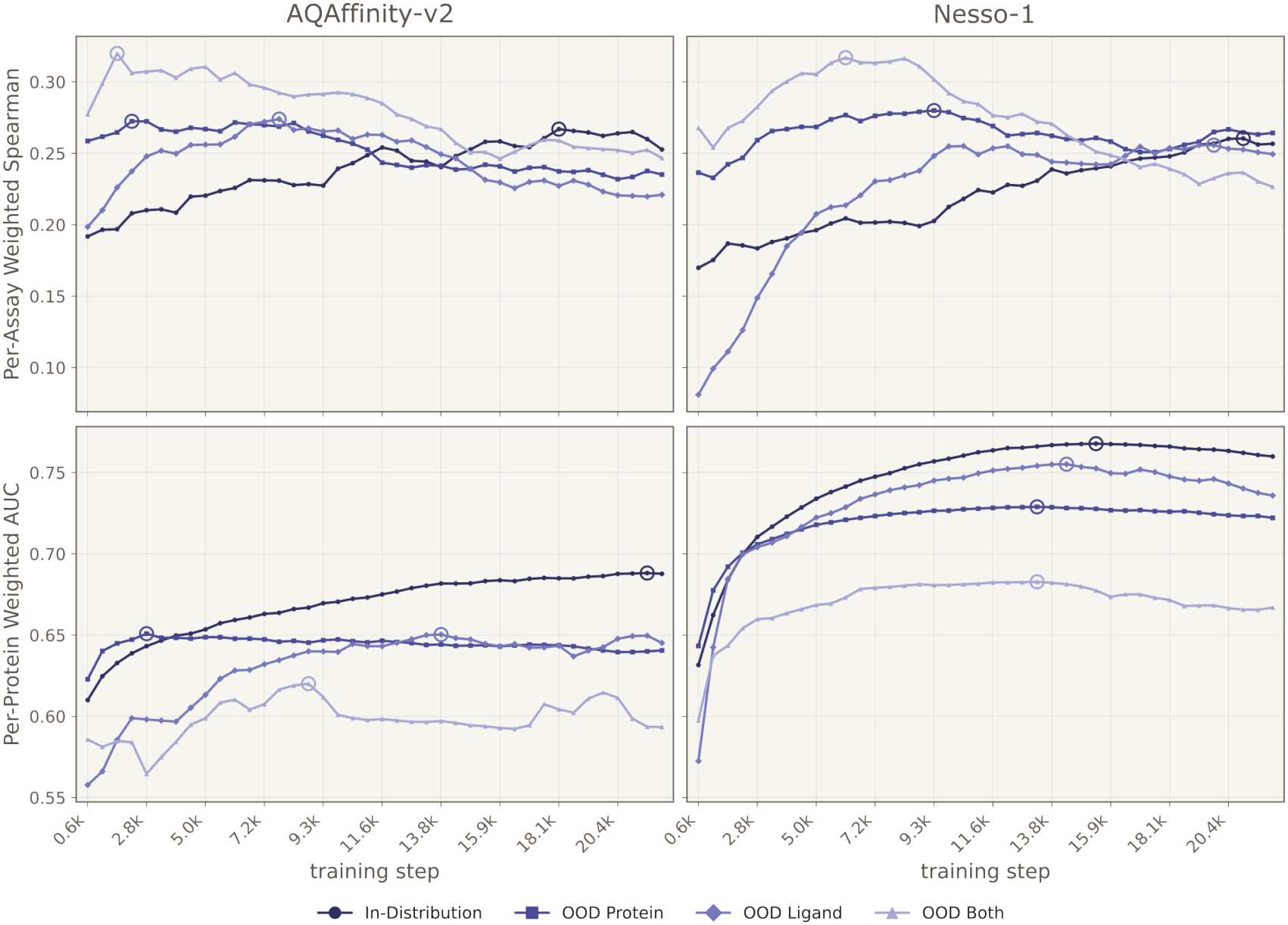
Model performance by bin and modality for AQAffinity-v2 on the left and Nesso-1 on the right. We clearly see overtraining, with the different heads training at different speeds. The top shows performance for *K*_*i*_/*K*_*d*_ per-assay weighted Spearman and the bottom shows the classification head AUC

### Structure-based representations do not yield superior out-of-domain generalization

Recent literature has increasingly favored computationally expensive, structure-aware models. This was driven by the assumption that including explicit or implicit structural and geometric representations yields superior performance for affinity prediction and hit-finding. A potential argument in favor of this hypothesis is the strong dependence of protein-ligand interaction strengths on the relative structural arrangement of their respective atoms. Hence, providing accurate pose information of ligands in binding sites may improve affinity prediction accuracy. That said, the atomic interactions driving ligand binding affinity are highly sensitive to small structural changes of the ligand or the binding site. Despite impressive performance improvements, the prediction of binding poses at the accuracy required to resolve such correlations remains a major outstanding challenge for co-folding models. Hence, it remains in our opinion an open question to what extent co-folding-based affinity prediction models benefit from structural priors, or simply memorize ligand or protein features.

We sought to explore the relationship between performance and similarity of the protein-ligand system to the training data more closely. To do this, we developed degradation curves showing the change in performance across bins of the joint protein-ligand similarity. This joint similarity is a simple average of the maximum protein, and maximum ligand similarity to any training point. This showed reduced MSE as similarity increased, but the same trend exists for a naive predictor that always outputs the per-assay mean (see Figure 13). This indicates that high similarity systems tend to have low variance. To accomodate for this, in Figure 5 we show the relationship between model performance and joint protein-ligand similarity with the mean predictor performance subtracted off. In this plot we show the MSE across pairwise difference in predictions between two ligands within the same assay. For the following discussion we define similarity of a *pair* of protein-ligand systems as the similarity of the least similar system to the training data. For pairs in a given similarity bin to the training data, we compute the mean-squared error 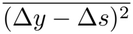 of predicted affinity difference Δ*y* and actual difference Δ*s*, and subtract the mean squared error 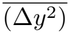 of the naive predictor. We show results for both an ID optimized (left) and an OOD-both optimized checkpoint (right). The shaded regions about the lines are the bootstrapped 95% confidence intervals. As can be seen in the figure, when we select ID optimized checkpoints the structure-based approaches perform similarly to the ligand-only model and are marginally outperformed at most of the bin thresholds by the molecular weight baseline. When we select OOD optimized checkpoints, the structure-based approaches marginally outperform the other models for low similarity systems. This offers some promise to their utility but all models are still far from useful for predicting binding affinity values (regression) today (Figure 3).

**Figure 5:**
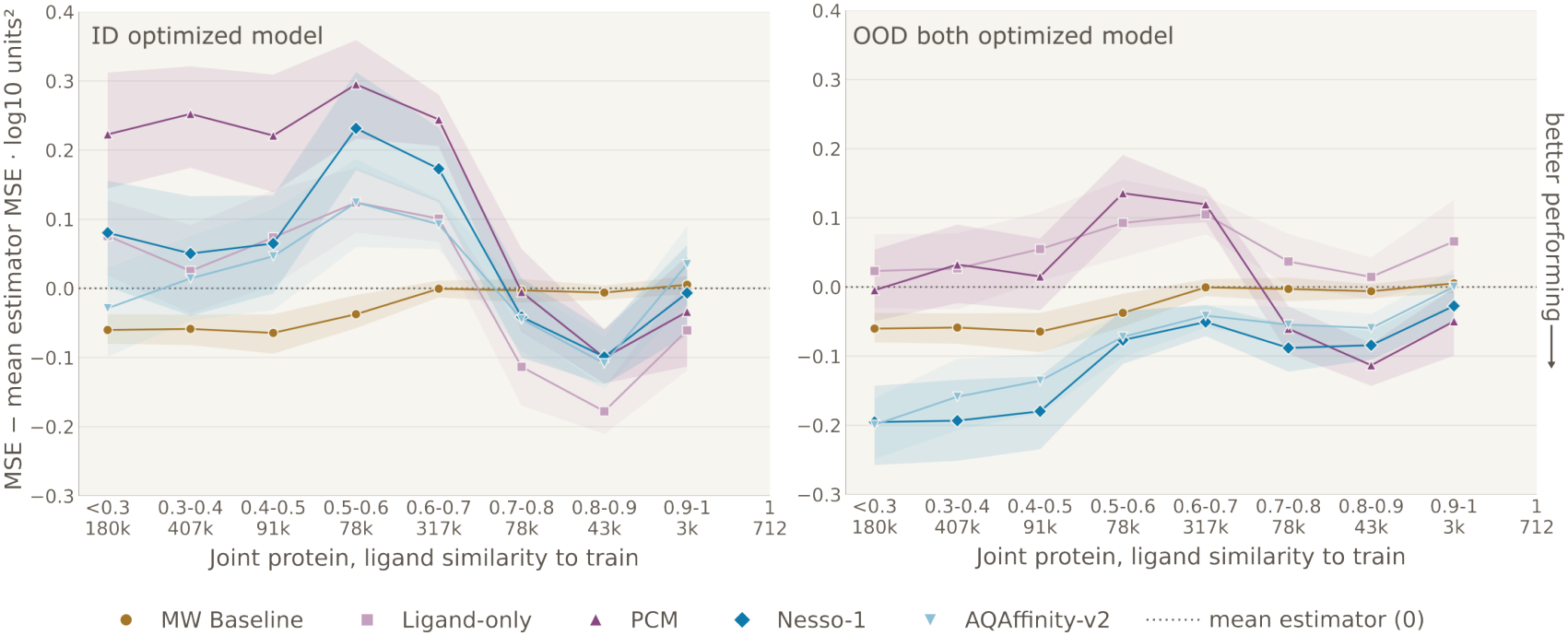
A comparison of performance for a model optimized for ID performance (left) and OOD Both performance (right) across the joint protein-ligand similarity space. Shaded regions are the per-model bootstrapped 95% confidence intervals.

### Assessing model performance on public benchmarks

To contextualize our models against prior literature, we evaluated all four architectures and the molecular weight (MW) baseline on two widely used public benchmarks: CASP16 (L3000 only) and OpenBind (Figure 6). Here, we use checkpoints that are optimized for ID regression performance. Consistent with published reports, ML architectures typically perform comparably on these benchmarks, matching and in some cases exceeding the MW baseline. Notably, however, these evaluations expose a sharp disconnect between rank-ordering metrics and absolute predictive accuracy: models can achieve respectable Spearman rank correlations (*ρ*) despite exhibiting high root mean squared error (RMSE).

**Figure 6:**
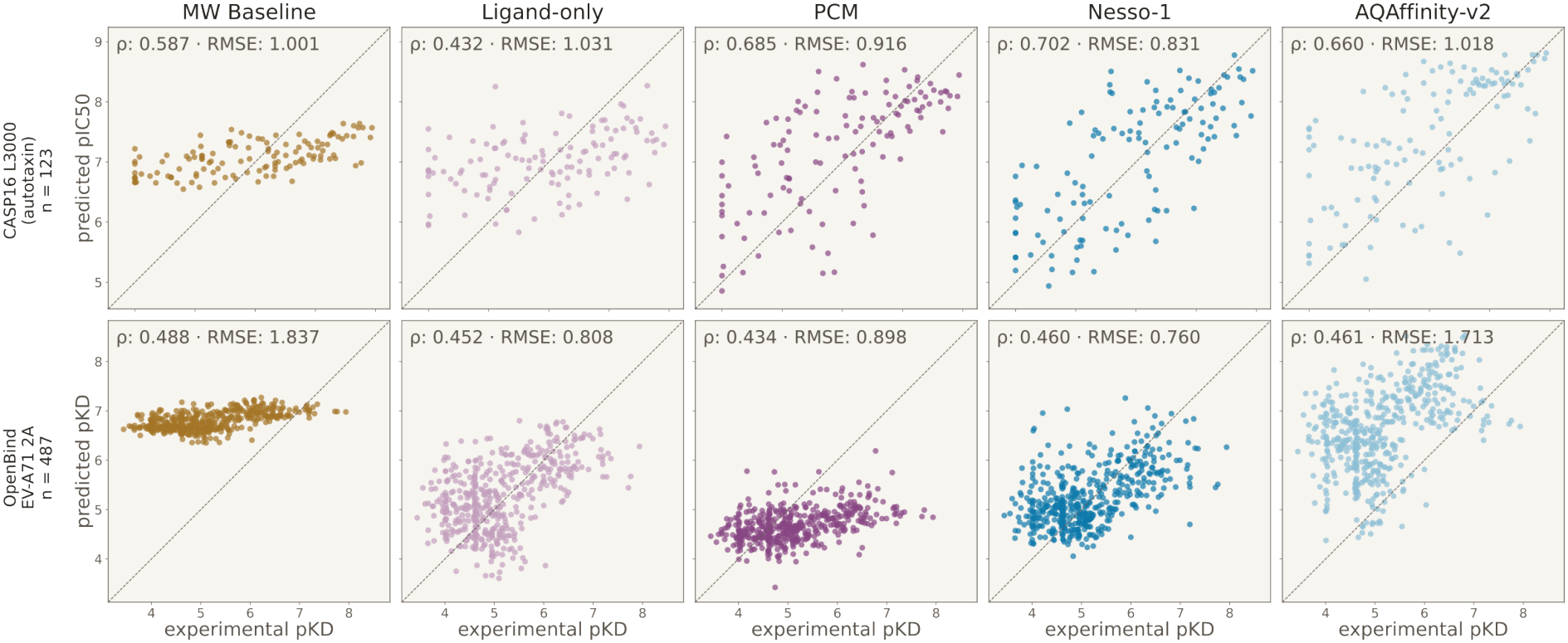
Parity plots for the five models considered across two public benchmarks: CASP16 and OpenBind.

More importantly, evaluating our models on CASP16 and OpenBind highlights a fundamental limitation in measuring progress for binding affinity models. Both benchmarks consist of a single protein target and a relatively small number of ligand measurements (*N* = 123 and *N* = 487, respectively). Note, three systems are missing from OpenBind (*N* = 490) because they failed initialization for the AQAffinity-v2 model.

Because model performance varies substantially across individual assays and protein families, evaluating architectures on a single target provides a poor estimate of broader performance. Under these sample sizes, small differences between architectures are easily dominated by target-specific variance rather than genuine differences in modeling capacity. Consequently, while these public benchmarks offer a convenient point of comparison to prior work, single-target datasets of this scale lack the statistical power required to reliably differentiate model architectures, define modeling success, or guide methodological decision-making. Meaningful evaluation of binding affinity models requires large-scale, multi-target, leakage-controlled benchmarks like the bipartite splits introduced in this study.

## Methods

### Data Curation

Both the classification and regression datasets share common ligand preprocessing. All SMILES were standardized using the ChEMBL Structure Pipeline (salt stripping, charge neutralization, parent-molecule extraction, and canonical SMILES generation). Compounds matching any substructure in the PAINS (pan-assay interference compounds) catalog were then removed using the RDKit Filter Catalog, and ligands with more than 50 heavy atoms were excluded. Both pipelines also employ LLM-based assay quality assessment using Claude Opus 5 (Anthropic) to supplement automated filters, as described below. The overall curation strategy roughly follows the approach described for affinity data curation in Boltz-2^40^, with dataset-specific adaptations.

#### Regression Task

Quantitative binding affinity data (IC_50_, K_i_, and K_d_) was aggregated from ChEMBL and BindingDB, retaining only exact-equality measurements. All values were converted to pActivity (− log_10_ of the molar concentration). Each source was independently extracted with source-specific query criteria (Supplementary Table 2). Mutant protein sequences were retained across both sources: ChEMBL variant sequences were resolved from the variant sequence table and BindingDB assay chain sequences were used as provided.

We used ChEMBL as the highest precedence source, and retained only single-protein binding and functional assays with a confidence level ≥ 8. Rows sharing a document identifier (DOI or PubMed ID) between sources were removed from the lower-precedence source (BindingDB). Next, assays were split into units of (assay, accession, document, measurement type) and merged, dropping assays from BindingDB where at least 50% of their measurement values matched retained data from ChEMBL within rounding error (Supplementary Table 3). After overlap removal, per-source high-confidence filters were applied, followed by the shared ligand filters and a series of assay-level quality filters targeting minimum size, structural diversity, activity range, and annotation quality (Supplementary Table 3). As a final quality gate, each assay was evaluated by Claude Opus 5 on a 1–5 quality scale based on its source description and protein sequence alignment to the canonical UniProt entry; only assays scoring ≥3 were retained.

**Table 2:** Per-source extraction criteria for the regression dataset.

| Source | Query scope | Mutant handling | High-confidence criterion |
|---|---|---|---|
| ChEMBL | Single-protein tar-gets; activity types IC<sub>50</sub>, K<sub>i</sub>, K<sub>d</sub> in nM; data_validity_comment null or ‘Manually validated’; no potential duplicates | Included (variant se-quences resolved from variant_sequences table; unclassifiable vari-ants excluded) | Confidence score ≥ 8 and assay type ∈ {B, F} |
| BindingDB | Single-chain targets; at least one of K<sub>i</sub>, IC<sub>50</sub>, K<sub>d</sub> non-null; Curation_DataSource ≠ ‘ChEMBL’; must have PubChem AID | Included (assay chain se-quence used as provided) | Always True (no source-level quality metadata) |

**Table 3:** Overlap removal and curation thresholds for the regression dataset.

| Parameter | Value |
|---|---|
| Source precedence | ChEMBL > BindingDB |
| Copy detection: pActivity tolerance | 0.05 |
| Copy detection: minimum copy fraction | 0.50 |
| SMILES standardizer | ChEMBL Structure Pipeline |
| PAINS filter | RDKit FilterCatalog (PAINS catalog) |
| Max. heavy atoms | 50 |
| Qualifier filter | Exact equality (=) only |
| Min. data points per assay | 10 |
| Min. mean pairwise Tanimoto (ECFP4, 2048 bits, chiral) | 0.25 |
| Tanimoto sample size (if assay exceeds this) | 100 |
| Min. activity standard deviation | 0.25 |
| Min. unique activity values | 10 |
| Min. unique-to-total activity ratio | 0.20 |
| Max. pActivity (whole assay dropped if exceeded) | 12.0 (≡ 1 pM) |
| LLM quality model | Claude Opus 5 (Anthropic) |
| LLM min. quality score | 3 (on 1–5 scale) |

#### Classification Task

The classification dataset was curated from the PubChem BioAssay database using four files from the PubChem FTP site (snapshot 2026-10-08). Assay descriptions were downloaded via the PubChem PUG REST API and classified by Claude Opus 5 along four axes: assay type (Biochemical, Cell-Based, Other), category (Screening, Confirmatory, Counter-Screen, Other), confirmation status (Self-Confirmatory or Needs-Confirmation, for screening assays), and red flags (Target Mismatch, Multi-Protein, Clean, Other). Only Biochemical assays without red flags were retained for screening and confirmatory roles; assays deposited by ChEMBL or BindingDB were excluded, as these represent literature-derived binding data rather than primary screening campaigns.

Active compounds were identified as those with an “Active” outcome in a screening assay, confirmed by either a separate confirmatory assay or the screening assay itself when classified as self-confirmatory (e.g., quantitative HTS with a full concentration series). Compounds active in any counter-screen assay were excluded. For the training data, the resulting active-compounds-set was supplemented with compounds from the regression pipeline with regression measurements having pActivity ≥ 6.0. Conflicting labels were resolved by bidirectional removal; any (SMILES, protein sequence) pair labeled both active and inactive from any source was dropped from both sets. Note that no active augmentation from regression data points was done for the four validation sets.

For every target with identified actives, we search the PubChem database for all associated inactive compounds on the same target (not necessarily the same assay) to create a candidate pool of inactives. Inactive compounds for a given target were then subselected from this pool using a diversity-aware and hardness-prioritized strategy. This was done with the goal to both select chemically diverse ligands and avoid trivially inactive compounds. To achieve this, the candidate inactive compounds were ranked by maximum ECFP4 Tanimoto similarity to the group’s actives (most similar first), and a greedy leader-picker retained compounds whose pairwise Tanimoto similarity remained below 0.7 (Morgan radius 2, 2048 bits, chirality-sensitive). Active compounds were similarly diversified. Each protein group targeted a 1:9 active-to-inactive ratio; groups with insufficient inactives had actives trimmed to maintain balance. Full parameters are given in Supplementary Table 4.

**Table 4:** Classification dataset curation parameters.

| Parameter | Value |
|---|---|
| Source | PubChem BioAssay FTP (snapshot 2026-10-08) |
| SMILES standardizer | ChEMBL Structure Pipeline |
| PAINS filter | RDKit FilterCatalog (PAINS catalog) |
| Max. protein sequences per assay | 1 |
| Max. heavy atoms | 50 |
| LLM assay classifier | Claude Opus 5 (Anthropic) |
| Assay type required | Biochemical (screening and confirmatory) |
| Active:inactive ratio | 1:9 per protein group |
| Diversity filter | ECFP4 Tanimoto < 0.7 (Morgan radius 2, 2048 bits, chiral) |
| Decoy ranking | Hardness (max. Tanimoto to group actives) |
| Min. regression pActivity for active label | 6.0 |
| Deduplication key | (SMILES, Protein Sequence) within protein group |

#### Bipartite Domain-Split Optimization

To rigorously evaluate model generalization across the bipartite protein-ligand system, we implemented a joint domain-split optimization pipeline that partitions binding affinity data into one training and four distinct validation sets, strictly observing our cutoffs to avoid data leakage. The four different validation sets were selected in the following way: for any protein *i* and ligand *l* in the corresponding validation set, and protein *j* and ligand *m* in the training set the following conditions are satisfied:

- **In Domain (ID)**: max_*j*_[seqsim(*i, j*)] ≥ 0.5, max_*m*_[tanimotosim(FP(*l*), FP(*m*))] ≥ 0.35
- **OOD ligand**: max_*j*_[seqsim(*i, j*)] ≥ 0.5, max_*m*_[tanimotosim(FP(*l*), FP(*m*))] < 0.35
- **OOD protein**: max_*j*_[seqsim(*i, j*)] < 0.5, max_*m*_[tanimotosim(FP(*l*), FP(*m*))] ≥ 0.35
- **OOD both**: max_*j*_[seqsim(*i, j*)] < 0.5, max_*m*_[tanimotosim(FP(*l*), FP(*m*))] < 0.35

Thresholds for sequence similarity (MMseqs2) and ligand similarity (Tanimoto similarity on Morgan fingerprints) were chosen according the known best practices^56^. To do this, we constructed two completely deterministic hypergraphs (one for proteins and one for ligands), where each node is a protein/ligand and each edge encodes a similarity greater than our threshold. Because independent, separate splitting of ligands and proteins yields heavily imbalanced intersection quadrants and heavily restricts the intersectional OOD dataset, we co-optimized domain selections.

The partitioning pipeline consists of three stages: (1) condensing the massive similarity graphs into dense sub-graphs using Leiden community detection^69^, (2) solving a Mixed-Integer Linear Program (MILP) over the resulting community meta-graphs to generate a feasible initial macroscopic split, and (3) applying simulated annealing to refine individual entity assignments at the micro-level. This annealing process strictly enforces a zero-leakage invariant, where any boundary entity sharing an edge with a training node is atomically relegated to an in-domain validation set, while driving the optimization to ensure that a sufficient amount of data populates each critical split category (validation ID, validation OOD protein, validation OOD ligand, and validation OOD both).

## Models

### Molecular weight

As a minimal reference model, we included a molecular-weight-only baseline to quantify how much predictive signal arises from ligand size alone. Exact molecular weights were computed from SMILES strings using RDKit. For ranking metrics (per-assay AUC, enrichment factor, and Spearman correlation), we used the raw molecular weight directly as the predicted score, requiring no fitted parameters. For error metrics (MSE, residual variance), we fit a univariate ordinary least-squares regression from molecular weight to pActivity on the training set, then applied the learned affine transformation to each validation split. This two-track evaluation ensures that ranking metrics reflect the pure informational content of molecular weight, while error metrics remain in calibrated pActivity units for fair comparison with the trained models. The same fitted model was applied without modification to the CASP16 and OpenBind external benchmarks.

### Ligand-only

#### Architecture

The ligand-only baseline encodes each ligand as a 2048-bit Morgan fingerprint (radius 2, chirality-aware) concatenated with 12 RDKit molecular descriptors (z-scored over the training set). The fingerprint counts pass through a linear layer, batch normalization, and GELU activation to produce a 2048-dimensional encoding. Each target protein is represented by a learned 256-dimensional embedding. The model never sees the protein sequence or structure. The concatenated ligand encoding, target embedding, and molecular descriptors feed into a 3-layer MLP (2048 hidden units, batch norm + GELU between layers) that outputs a scalar. A learned per-target bias is added to the output, and for regression, an additional per-measurement-type bias (IC50, *K*_*i*_, or *K*_*d*_) is added.

#### Training

The model is trained on the full train split for 25 epochs, with benchmark specific checkpoint selection used for prediction. The loss is mean squared error (MSE) for regression and basic cross entropy (BCE)-with-logits for classification. Optimization uses Adam with a Noam-like learning rate schedule: 2 epochs of linear warmup from 1e-4 to 1e-3, followed by 23 epochs of cosine decay back to 1e-4, stepped per batch. Batch size is 256. Validation proteins not seen during training borrow the learned embedding of their closest MMseqs2 match (by bit score) among training targets with at least 100 rows.

### PCM

#### Architecture

We employ a PCM approach in which protein and ligand features are jointly encoded and used to predict binding affinity. Protein sequences are represented by 1,280-dimensional embeddings extracted from a pretrained Evolutionary Scale Modeling 2 (ESM-2)^70^ model (650M parameters), and small molecules are represented by 2,048-bit Morgan circular fingerprints (radius 2). These feature vectors are concatenated to form a 3,328-dimensional input representation for each protein-ligand pair.

The prediction model is a multi-head feedforward neural network with approximately 6.4 million parameters. A shared trunk consisting of three fully connected layers (1,024 units each) with batch normalization, ReLU activations, and dropout produces a learned embedding for each input. Two task-specific prediction heads branch from this shared representation: one shared regression head for IC50 and *K*_*i*_/*K*_*d*_ data, and one binary classification head. Each head is a single hidden layer of 300 units. Regression heads produce a point prediction. The classification head follows the same architecture, outputting a single logit.

#### Training

Architecture hyperparameters were selected through a 30-trial Optuna^71^ sweep searching over trunk depth and width, head sizes, dropout rate, learning rate, batch size, and number of epochs. The sweep selected qualitative choices, which informed the final architecture: three-layer trunk, batch normalization enabled, moderate dropout. It was performed with cross validation partitioning the training data, so the validation splits were not used for hyperparameter selection. The model identified has 1,024-unit trunk layers and a batch size of 4,096. The model was trained for 50 epochs with a learning rate of 5 × 10^−4^, dropout of 0.1, and Adam optimization. After the hyperparameter sweep with train subset cross-validation, the model was refit on the combined full training dataset to produce the final pretrained checkpoints. Over this training run, we selected the three optimal checkpoints used for results by evaluating metrics on the leakage-controlled validation set (optimized for ID regression, OOD Both regression - Figure 5 only, and ID AUC).

### Nesso-1

#### Training

Nesso-1 was released without training code, so we re-implemented a training protocol following published results from Nesso-1 and Boltz-2. We froze the bulk of the model and only trained the affinity head. Every batch the model sees is either drawn from the active-inactive set, and will then consist out of 1 active and 4 inactives, or it will be drawn from a single regression assay. We used a relative weighting ensuring that the model sees classification and affinity batches proportional to the number of respectively affinity and classification datapoints in the training set. We trained the affinity head using the same cliffloss proposed in the Boltz-2 paper (a relative weighting of 0.9, absolute 0.1) for IC50 batches, a focal loss for hit detection and a mean squared error term for the *K*_*i*_/*K*_*d*_ values.

### AQAffinity-v2

#### Architecture

AQAffinity predicts protein-ligand binding affinity starting from the internal representation of the Openfold3-Openbind0 model. A single trunk pass over the full complex yields the input single representation, the pair representation, and (through OpenFold3’s own distogram head) a 64-bin distance distribution for every token pair. The binding pocket is defined as all receptor tokens whose expected distance to the nearest ligand token is within 15 Å. The trunk outputs are cropped to this pocket. The head builds a fresh pair tensor from outer-sum projections of the single representation, adds a projection of the trunk pair representation, and conditions it residually on the distogram probabilities. This tensor is refined by two SwiGLU transitions followed by an eight-block pair-only Pairformer stack, attending over protein-ligand and intra-ligand pairs only. The refined pair features are mean-pooled over the protein-ligand and intra-ligand pairs and passed through small ReLU MLPs to two scalar outputs: a regression head for the affinity and a classifier head for binder-versus-decoy.

#### Training

Training draws batches of five complexes from one assay at a time and mixes three data sources: *K*_*i*_/*K*_*d*_ measurements under a mean-squared-error loss, IC50 measurements under a “cliff” loss that combines a Huber term on absolute values with a pairwise Huber term on within-assay differences, and decoy values under a focal loss. We optimized with AdamW, dropout on the incoming trunk features and inside the Pairformer, and an exponential moving average of the weights is used for evaluation.

## Calculating performance metrics

Classification performance was assessed using the area under the receiver operating characteristic curve (ROC AUC) and EF@5%, which measures the fold-enrichment of true actives recovered in the top 5% of model-ranked compounds relative to random selection. Regression performance was assessed using Spearman’s rank correlation coefficient between predicted and experimentally measured binding affinities. For all three metrics, we report per-assay weighted means: each metric is first computed within individual assays, then aggregated as a weighted average where each assay contributes in proportion to its number of observations. Compared to an unweighted mean across assays, this gives greater influence to larger assays. For *K*_*i*_/*K*_*d*_ regression, we additionally report a global Spearman correlation computed across all data points without grouping by assay. Confidence intervals were obtained by bootstrap resampling (primarily 1000 iterations for 95% CI but we also used 200 iterations with Poisson bootstrap for the pairwise comparisons in Figure 5).

## Conclusion

Evaluating deep-learning affinity models under rigorous, leakage-controlled conditions reveals a sobering gap between perceived and actual progress in the field. Across both sequence-based and structure-informed architectures, no current model reliably predicts quantitative binding affinities for unseen protein-ligand systems. While recent literature has reported substantial performance gains from increasingly complex, co-folding-based architectures, our controlled direct comparisons suggest that much of this apparent differentiation may be driven by inconsistent training sets, memorization, and unintended train-test leakage rather than genuine improvements in out-of-domain generalization. When evaluated on the same leakage-controlled bipartite splits, costly structural priors offer no meaningful advantage over orders-of-magnitude cheaper proteochemometric and ligand-only baselines.

Our findings clarify where machine learning can deliver immediate value: in early-stage drug discovery *hit-finding* campaigns. Although quantitative regression remains unreliable even in-domain, models trained on large-scale high-throughput classification data retain practical utility even for highly out-of-domain systems. Bridging the gap from coarse hit-finding to truly generalizable affinity prediction (necessary for *hit-to-lead* and *lead-optimization* campaigns) will require a shift in how the community benchmarks progress. Single-target public benchmarks and incompletely devised splits obscure regression failures. By publicly releasing our curated dataset, leakage-controlled bipartite splits, and trained baseline models, we aim to establish a transparent standard that enables researchers to separate true generalization from memorization.

## Data, code and model availability

The training and validation data are made publicly available at https://huggingface.co/datasets/SandboxAQ/CLAP-BAQ27 under the Apache 2.0 license. The code for model training and model checkpoints are made publicly available at https://huggingface.co/SandboxAQ/AQAffinity-v2

## Contributions

B.W.: Conceptualization, Formal analysis, Investigation, Methodology, Validation, Visualization, Writing – original draft

M.vD.: Conceptualization, Formal analysis, Investigation, Methodology, Software, Validation, Visualization, Writing – original draft

M.N.: Conceptualization, Data Curation, Investigation, Methodology, Software, Writing – original draft

J.A.: Methodology

K.R.: Conceptualization, Methodology, Software, Writing – review & editing

P.P.Z.: Software

R.H.: Software

P.K.J.: Software, Investigation, Writing – review & editing

M.G.: Supervision, Conceptualization, Software, Writing – original draft

## Acknowledgements

We gratefully acknowledge Patrick Walters, Jan Domanski, Benjamin Shields and Mary Pitman for valuable feedback and discussions.

## Supplementary Information

### Data Curation

#### Regression

#### Database-specific adjustments

BindingDB does not provide native assay identifiers. Entries were restricted to those with a PubChem AID, which was used as the assay identifier, otherwise LLM based filtering could not be applied. BindingDB copies of ChEMBL data (Curation_DataSource = ‘ChEMBL’) were excluded because they lose mutant annotation.

#### Overlap removal

Cross-source deduplication proceeded in two stages. First, any row from BindingDB whose DOI or PubMed ID appeared in a ChEMBL was removed (*document removal*). Second, assays were split so that each unit comprised a single (assay, accession, document, measurement type) combination. A BindingDB assay was identified as a copy if at least 50% of its rows matched a retained ChEMBL assay on the same accession, measurement type, standardized SMILES, and pActivity (within 0.05). Copy assays were dropped. Among remaining non-copy assays, individual rows were removed when a retained ChEMBL assay was itself ≥50% contained within the BindingDB assay, to handle cases where a BindingDB assay is the union of several ChEMBL assays plus additional compounds.

#### Post-merge filters

After overlap removal, the high-confidence filter was applied per source (Table 2). The following regression-specific filters were then applied in order: qualifier filter (all non-exact-equality values discarded); minimum assay size (≥10 data points); rows without protein sequences removed; PAINS and heavy-atom removal; minimum assay size re-applied after row removal; minimum mean pairwise Tanimoto similarity (≥0.25, ECFP4, 2048 bits, chirality-sensitive, sampled at 100 compounds for larger assays); minimum activity standard deviation (≥0.25); minimum unique activity values (≥10) with unique-to-total ratio ≥0.2; and exclusion of assays containing any pActivity above 12.0. As a final step, each surviving assay was evaluated by Claude Opus 5 for quality on a 1–5 scale, using the source assay description and comparison of the pipeline’s protein sequence to the canonical UniProt entry; only assays scoring ≥3 were retained.

#### pActivity conversion

All activity values were converted to pActivity as follows:

1. ChEMBL: The pchembl_value field was used when available; otherwise, pActivity was computed as 9 − log_10_(standard_value in nM).
2. BindingDB: Values reported in nM were converted as: pActivity = 9 − log_10_(value_nM).

#### Hidden-screen identification

The combined dataset (after overlap removal and high-confidence filtering, but before regression-specific filters) was scanned for assays resembling screens: assays with ≥100 unique compounds and a hit rate below 10%, where exact-equality measurements with pActivity ≥ 6.0 were labeled active and censored measurements (> or ≥) with pActivity ≤ 5.0 were labeled inactive. Assays originating from PubChem were excluded (the classification pipeline handles those directly). Each candidate hidden-screen assay was classified by Claude Opus 5 as Biochemical, Cell-Based, or Other, with red-flag annotation; only Biochemical assays without red flags were retained. The resulting hidden-screen labels were passed to the classification pipeline.

#### Deviation from Boltz-2

The regression curation largely follows the Boltz-2 prescription. One deliberate deviation was made: where Boltz-2 retains ‘>’ qualifiers for activities weaker than 10 µM and discards all ‘<’ qualifiers, we retained only exact-equality (=) measurements from each source. All censored values were discarded during the qualifier filter step.

### Classification

#### LLM-based assay classification

Assay descriptions were downloaded from the PubChem PUG REST API for all assays with a protein accession, excluding depositions originating from ChEMBL or BindingDB (which are literature sources, not primary screening campaigns). Each description was classified by Claude Opus 5 along four axes: assay type (Biochemical, Cell-Based, Other), assay category (Screening, Confirmatory, Counter-Screen, Other), confirmation type (Self-Confirmatory or Needs-Confirmation, for screening assays), and red flags (Target Mismatch, Multi-Protein, Clean, Other). Screening and Confirmatory assays were required to be Biochemical; counter-screen assays were retained regardless of type. Assays categorized as Other or carrying any red flag were dropped.

#### Active compound identification

A (SMILES, protein sequence) pair was labeled active if it satisfied three conditions: (1) an “Active” outcome in a usable screening assay; (2) confirmation by either a separate confirmatory assay also finding it active, or by the screening assay itself when classified as self-confirmatory (e.g., quantitative HTS with a full concentration series); and (3) no “Active” outcome in any counter-screen assay. The active set was deduplicated to one row per (AID, SMILES, protein sequence).

#### Regression pipeline integration

The active and inactive sets were supplemented with labels from the regression pipeline. Hidden-screen actives and inactives (described in the regression supplementary) were added directly. In addition, regression measurements with pActivity ≥ 6.0 were added as actives. After combining all sources, bidirectional conflict resolution was applied: any (SMILES, protein sequence) pair labeled both active and inactive from any source was removed from both the active and inactive sets.

#### Diversity filtering and inactive compound selection

Both actives and inactive compounds were diversified using a greedy leader-picker algorithm with ECFP4 fingerprints (Morgan radius 2, 2048 bits, chirality-sensitive). For actives within each protein group, compounds were processed in random order, retaining only those with Tanimoto similarity below 0.7 to all previously retained compounds. For inactives, candidates were first ranked by hardness (defined as the maximum Tanimoto similarity to any active in the group) so that structurally challenging inactives were considered first. The leader picker was then applied to ensure diversity among the selected inactives, targeting 9 inactives per active. Groups with insufficient inactives after diversity filtering had actives randomly trimmed until a 1:9 ratio was achieved, ensuring balanced labels across all groups.

### Claude Prompts

**Classification Prompt**

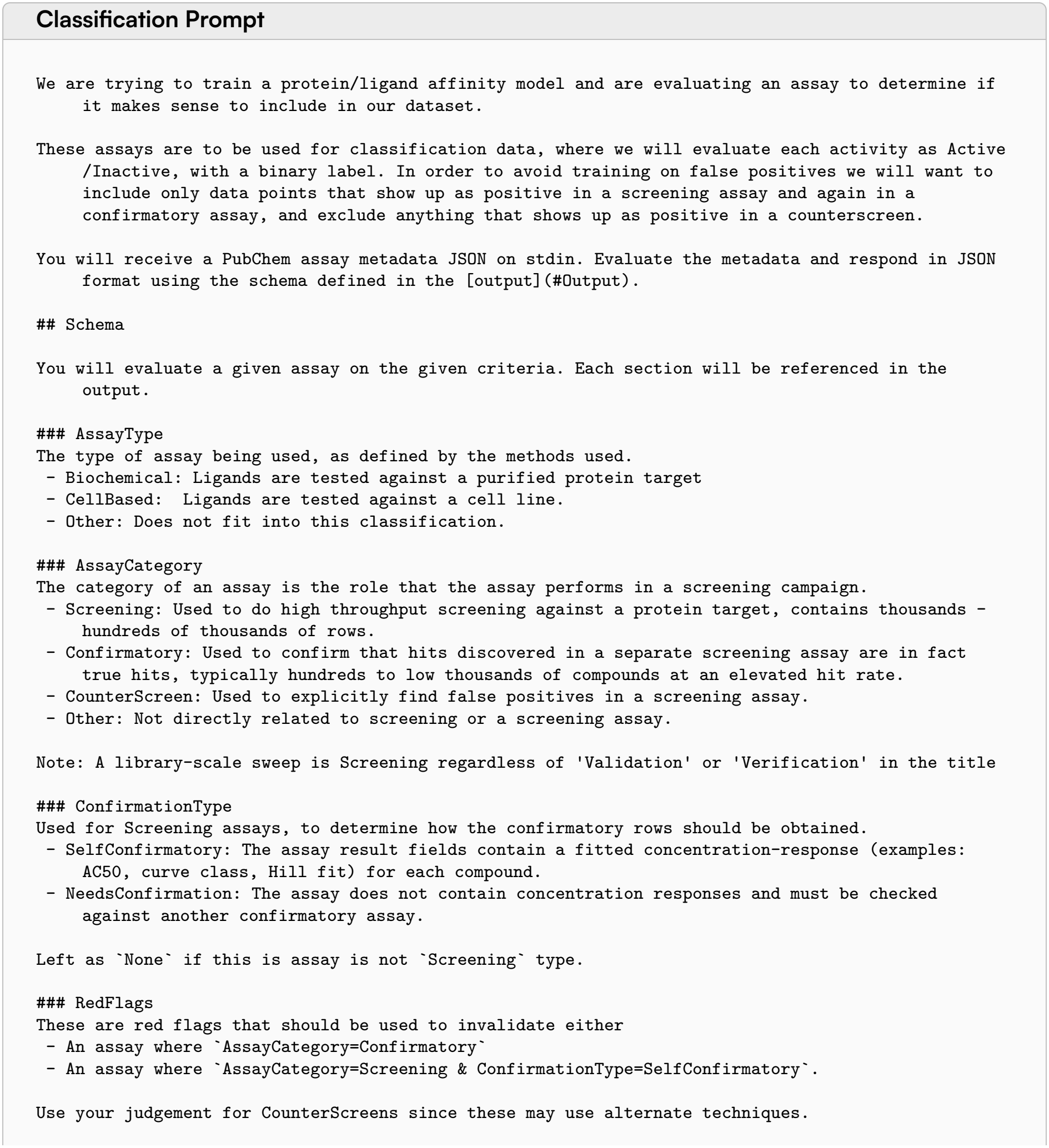

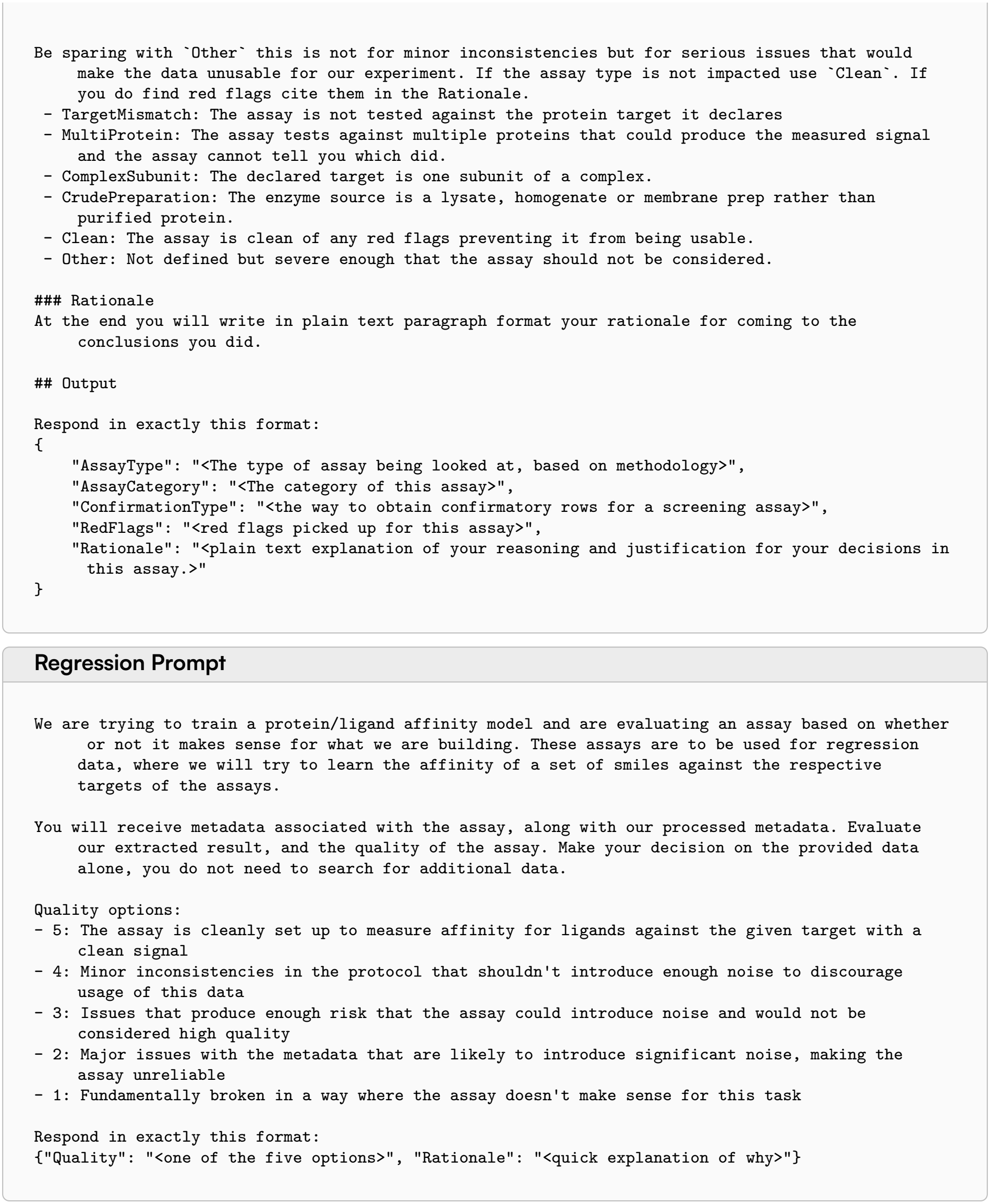

## Data Partitioning and Bipartite Split Optimization

Evaluating models on protein-ligand pairs requires classifying each pair into one of five splits: Train, in-domain validation, out-of-domain ligand (seen protein), out-of-domain protein (seen ligand), and out-of-domain both. Naive approaches fail here because of the high degree of graph interconnectedness (particularly for ligands). To address this, we developed a three-stage co-optimization pipeline.

### Graph Construction and Community Detection

We constructed a sparse ligand graph (1.4M nodes, 334M edges) connecting pairs with Tanimoto similarity ≥ 0.35, and a protein graph (2.9k nodes) connecting sequences with identity ≥ 0.50. Because the ligand graph features a giant connected component encompassing 99.8% of nodes, naive partitioning fails. To reduce problem dimensionality, we applied the Leiden algorithm to cluster nodes into naturally dense communities. This yielded 1.3k ligand communities and 1.5k protein communities.

### Joint MILP Initialization

We mapped the 3.2M protein-ligand training pairs to a sparse bipartite census matrix indexed by ligand and protein communities. A Mixed-Integer Linear Program (MILP) was formulated to assign each community to either an OOD or train state. The objective maximized the validation OOD both pair count minus a penalty for meta-graph cut edges, subject to maximum OOD entity fractions (0.3). Optimization was carried out using a standard MILP solver using early termination. We note that while this in general resulted in suboptimal solutions in terms of split sizes, the resulting splits still satisfy all imposed OOD and size constraints. The found feasible solution was then further optimized using a simulated annealing heuristic.

### Joint MILP Formulation

Let there be *I* ligand communities and *J* protein communities (after aggregating isolated singleton protein communities into size-bucketed super-communities to reduce solver dimensionality). Let *c*_*ij*_ denote the number of core protein-ligand pairs in census cell 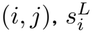 and 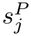 the sizes of ligand and protein communities respectively, and 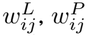 the edge weights of the ligand and protein community meta-graphs.

Binary variables *x*_*i*_ ∈ {0, 1} and *y*_*j*_ ∈ {0, 1} indicate whether ligand community *i* or protein community *j* is assigned to OOD. Continuous product variables *p*_*ij*_ ∈ [0, 1] linearize the product *x*_*i*_ · *y*_*j*_ for each census cell with at least 5 pairs. Continuous cut variables 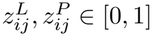 capture boundary disagreements across meta-graph edges.

The objective maximizes OOD-both pairs while penalizing meta-graph cuts:

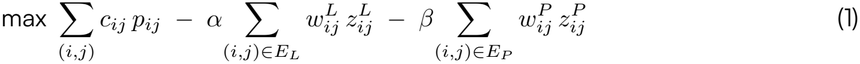

where *α* and *β* are specified weights that dictate the emphasis of penalty on cut ligand edges and cut protein edges, respectively. Subject to:

*Product linearization* (for each census cell (*i, j*)):

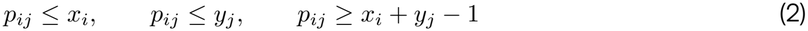

*Cut linearization* (for each ligand meta-graph edge (*i, j*) ∈ *E*_*L*_ and protein meta-graph edge (*i, j*) ∈ *E*_*P*_):

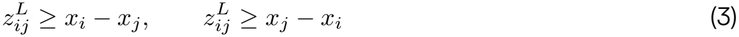

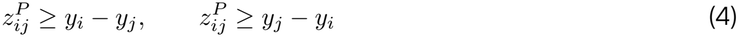

*Maximum OOD entity fractions*:

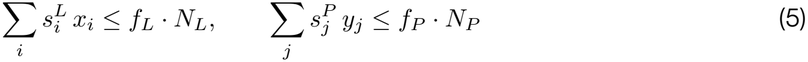

*Minimum pair counts per split category*:

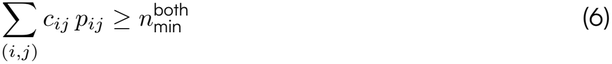

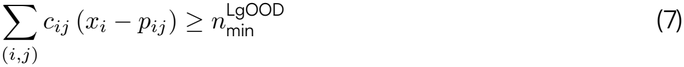

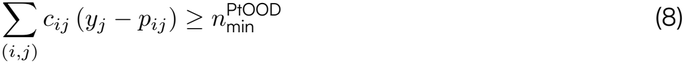

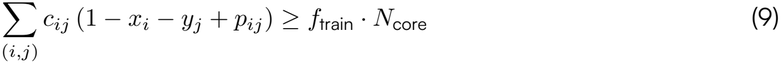

The MILP was solved using the HiGHS solver^72^ via Pyomo^73,74^ with a relative optimality gap of 1% and a wall-clock time limit of 30 minutes. Default penalty weights were *α* = *β* = 0.01, and maximum OOD entity fractions were *f*_*L*_ = *f*_*P*_ = 0.3.

### Simulated Annealing Refinement

To improve upon the community-level ILP assignments, we applied simulated annealing with Metropolis acceptance to optimize the full combinatorial space of individual entity assignments. Entities were designated as train (T), out-of-domain (O), or held-out (V). A strict leakage invariant was enforced during random proposal moves: any O-labeled node forming an edge with a newly assigned T-labeled node triggered the immediate reassignment of all conflicting neighbors to the held-out V state (allocating those overlapping boundary pairs to validation in-domain).The energy function minimized during annealing was:

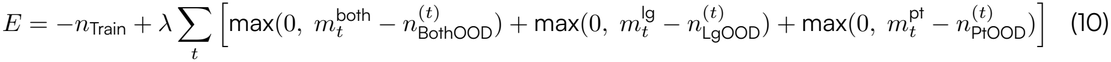

This formulation maximizes the total usable data for train, while penalizing splits that fail to meet a minimum fractional target of at least 1% of the training count for each measurement type *t*, except for *Ki*/*Kd* where this tresshold was set at 2%. Because the training set size fluctuates dynamically during optimization, an outer loop incrementally adjusted the minimum OOD targets (*m*_*t*_). The algorithm utilized a geometric cooling schedule and operated directly on compressed sparse row (CSR) representations for high-performance incremental pair-count bookkeeping, guaranteeing zero similarity leakage (according to our definitions) across all OOD splits by construction.

## Results

### Metric Calculation

Model performance was evaluated across four validation splits (in-distribution, OOD-protein, OOD-ligand, and OOD-both) using five complementary metrics spanning classification and regression tasks.

#### Classification AUC

For each protein target, we computed the area under the receiver operating characteristic curve (ROC AUC) using the model’s predicted binding score against the binary binding label. Targets containing only a single class were excluded. The reported value is the weighted mean across all eligible targets, where each target contributes in proportion to its number of observations.

#### Enrichment Factor at 5% (EF@5%)

For each protein target, predicted scores were ranked in descending order and the top 5% of compounds were selected. The enrichment factor was computed as the ratio of the active rate among the top-ranked compounds to the overall active rate in the target, so that a value of 1.0 indicates random performance and higher values indicate stronger early enrichment. Ties at the score cutoff were resolved by averaging over all possible orderings of the tied compounds. Targets with no active compounds were excluded, and the final value is the sample-count-weighted mean across targets.

#### IC50 Spearman Correlation

Within each assay, Spearman’s rank correlation coefficient was computed between the model’s predicted pIC50 value and the experimentally measured binding affinity. Assays with fewer than three valid observations were excluded. The reported value is the sample-count-weighted mean across all eligible assays.

#### *K*_*i*_/*K*_*d*_ Per-Assay Spearman Correlation

This metric follows the same procedure as the pIC50 Spearman correlation but is computed on the subset of data with *K*_*i*_ or *K*_*d*_ measurement types, which are pooled together. Correlations are computed within each assay and aggregated as a sample-count-weighted mean.

#### *K*_*i*_/*K*_*d*_ Global Spearman Correlation

Unlike the per-assay metrics above, this metric computes a single Spearman rank correlation across all *K*_*i*_ and *K*_*d*_ data points simultaneously, without grouping by assay. It captures the model’s ability to rank binding affinities across different protein targets, complementing the within-assay correlations.

#### Confidence intervals

For per-assay metrics (Spearman correlation, AUC, enrichment factor), the 95% confidence intervals were computed by bootstrap resampling at the assay level for per-assay weighted metrics to account for within-assay correlation among predictions. We used a standard nonparametric bootstrap: in each of 1,000 replicates, assays were resampled with replacement and the weighted mean of the per-assay metric was recomputed, weighting each assay by its number of valid measurements. The 2.5th and 97.5th percentiles of the bootstrap distribution defined the 95% confidence interval. For the global Spearman bootstrap, data points are resampled (not assays) in alignment with the metric.

For the within-assay affinity-difference curves (Figure 5), we used a Poisson bootstrap to compute 95% confidence intervals efficiently over the large number of compound pairs (∼2M). In each of 200 replicates, each assay was assigned an independent Poisson(1) weight, and the weighted mean squared error of prediction differences was recomputed within each similarity bin. This approach is asymptotically equivalent to the standard case-resampling bootstrap but avoids the need to explicitly reconstruct pair sets for each replicate. Bins containing fewer than 5 assays or 500 pairs were excluded. Confidence intervals were taken as the 2.5th and 97.5th percentiles of the resulting bootstrap distribution. For the relative plots (model MSE minus mean-estimator MSE), the difference was computed within each bootstrap replicate so that shared variance cancels (a paired bootstrap). In both cases, the same bootstrap weights were applied to all models within a given replicate, ensuring that confidence intervals are directly comparable across models.

### Correlation of per-assay performance across models

Figure 7 shows the performance of the two simple models appear fairly well correlated with one another. Interestingly though, the two structure models do not appear to be well correlated with one another in a manner that is distinguished from other models.

**Figure 7:**
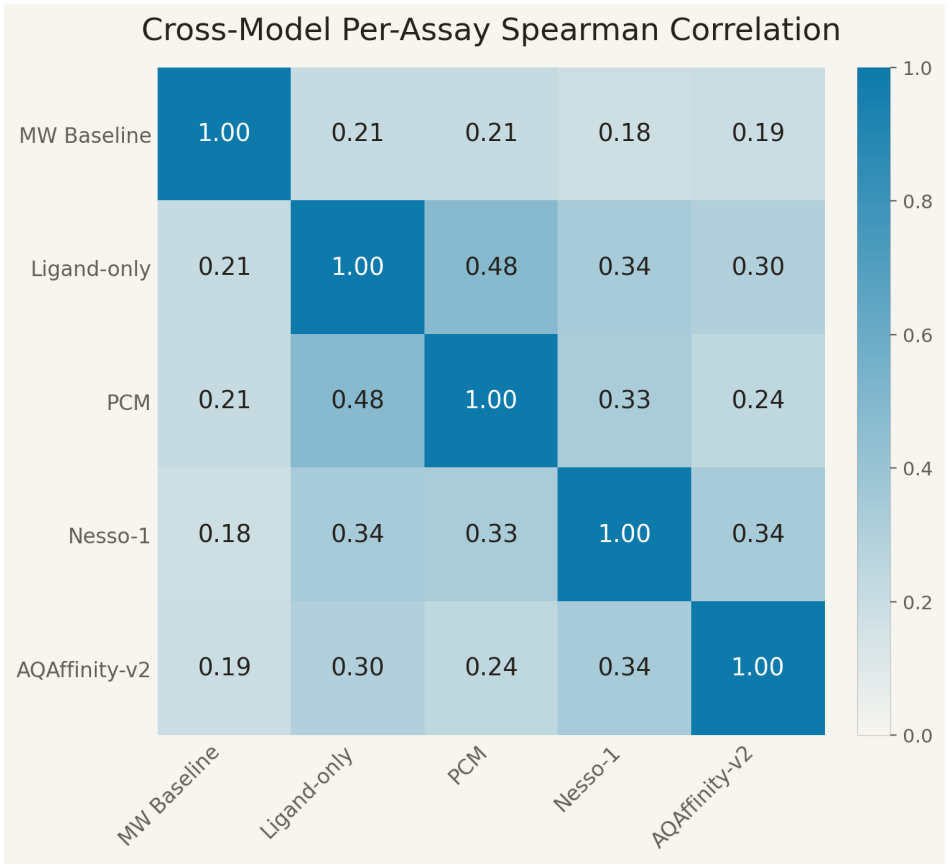
The Spearman correlation in per-assay performance between models across all of the validation splits.

### Assay-level feature associations with model performance

To identify metadata features associated with high per-assay ranking performance, we partitioned the 4,123 regression assays into high-performing (per-assay Spearman *ρ* > 0.4) and low-performing (*ρ*≤0.4) groups independently for each of the five models. We tested 23 features spanning assay-level properties (number of ligands, label variance, label mean, publication year, validation split, measurement type, data source), protein-level properties derived from the evaluation data (sequence length), and annotations retrieved from UniProt (protein family, EC number, subcellular location, organism, GO molecular function, functional and ligand keywords, protein existence level, taxonomic lineage, number of PDB structures, DrugBank entries, annotated domains, and binding sites, molecular weight). This is shown in Figure 8.

**Figure 8:**
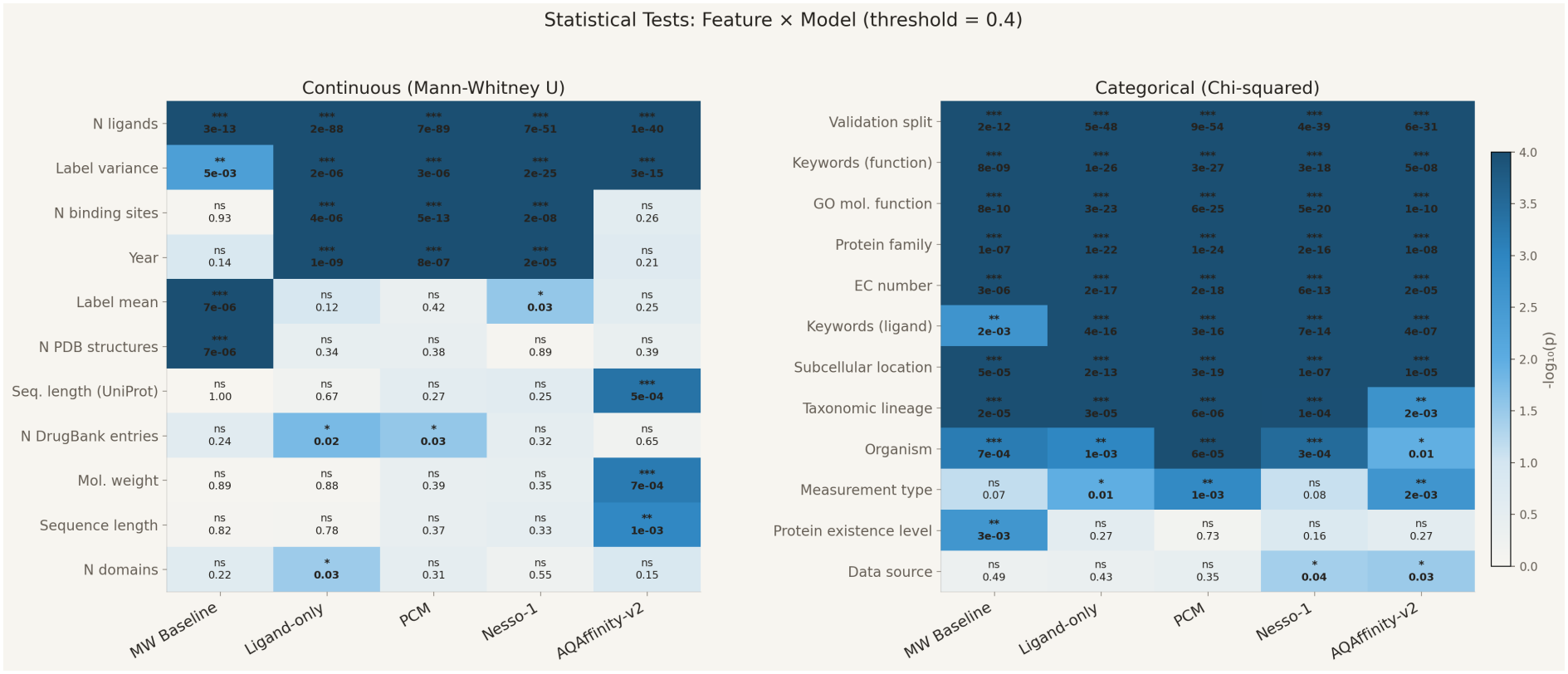
Per-model statistical tests of association between assay metadata features and high ranking performance (Spearman *ρ* > 0.4). Mann-Whitney U tests (continuous features) and chi-squared tests (categorical features) were applied. Color intensity reflects −log_10_(p), capped at 4. (^∗^*p <* 0.05, ^∗∗^*p* < 0.01, ^∗∗∗^*p* < 0.001) are annotated. ns = no significance (> 0.05)

For continuous features, we applied two-sided Mann-Whitney U tests comparing the feature distributions between high- and low-performing assay groups. For categorical features, we applied Pearson’s chi-squared test of independence on the contingency table of performance group × category membership. All tests were performed per model (5 models × 23 features = 115 tests). Significance thresholds are reported without multiple-testing correction as (^∗^*p* < 0.05, ^∗∗^*p* < 0.01, ^∗∗∗^*p* < 0.001). Depth of color indicates smaller *p* values.

### Exploring differences in experiments for the same protein-ligand system

In Figure 9 we show the disagreement between *K*_*i*_/*K*_*d*_ assays for exact protein-ligand system matches. 36.3% of cases have a disagreement greater than one order of magnitude. This can be used to interpret the predictive capabilities of models trained on this data.

**Figure 9:**
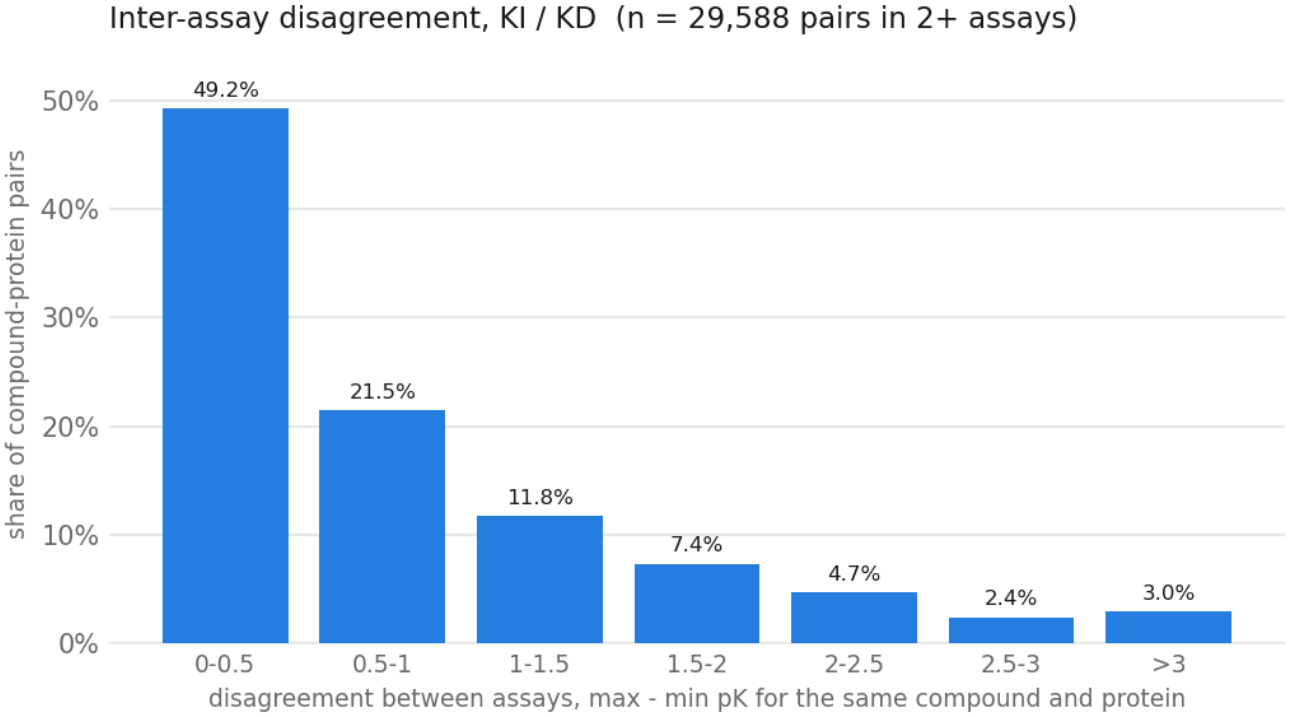
Disagreement in affinity value between exact *K*_*i*_/*K*_*d*_ measurements across assays.

**Figure 10:**
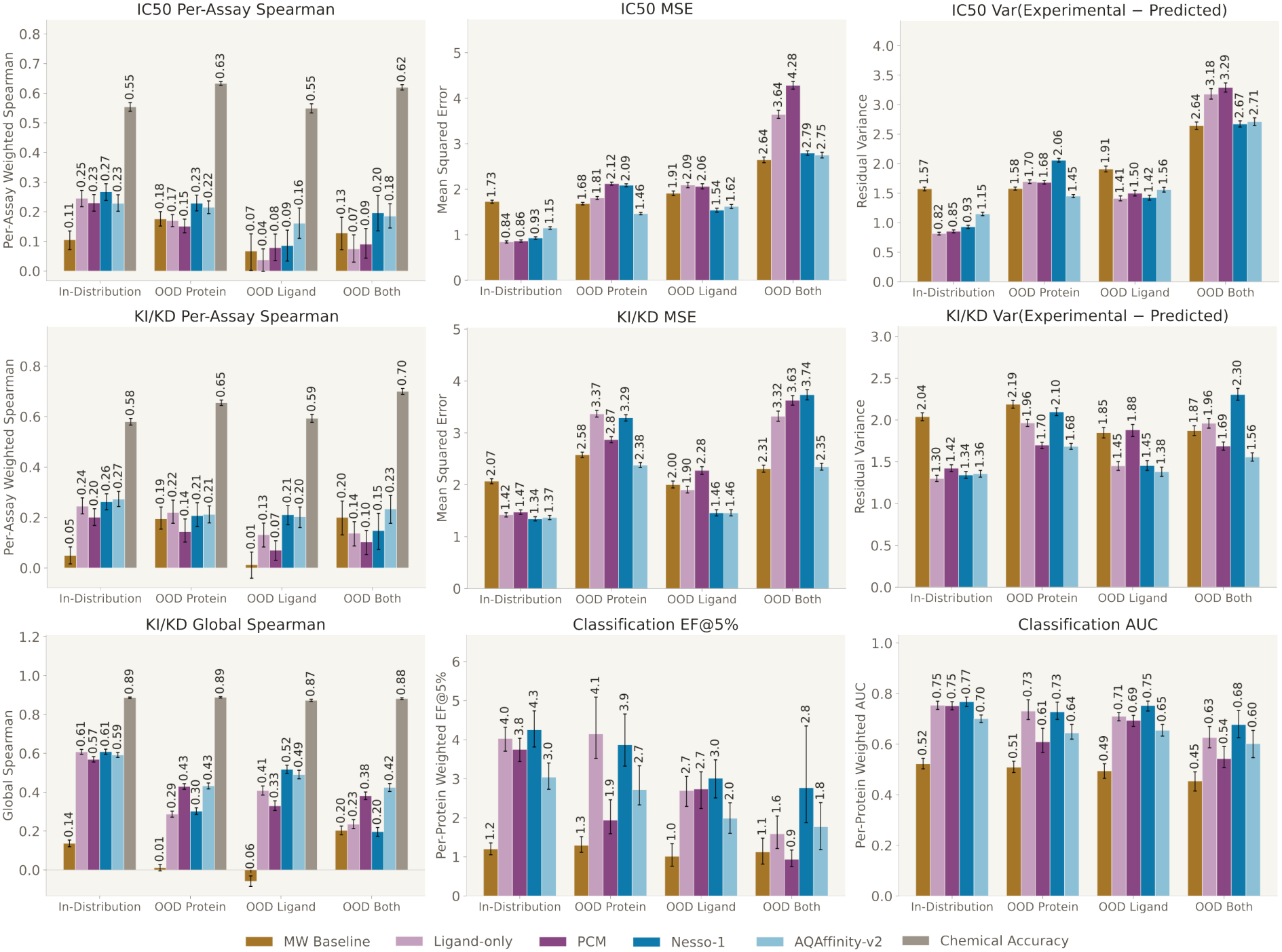
An expanded view of Fig. 3, showing more metrics across the models.

### Extended view of key model metrics

Figure 10 shows some additional views of performance across the four validation splits for the models trained. As a reminder, two checkpoints per model are shown in this figure: one that is optimized for ID regression performance and one that is optimized for ID AUC performance. The latter is used in the “Classification AUC” and “Classification EF@5%” subplots in the figure, while the former is used for all other plots. In addition to the plots already in the main text, here we compare the MSE, EF@5%, and residual variance (Var(Experimental-Predicted)) across models. In the case of residual variance, for each measurement type (IC50 and Ki/Kd separately) we computed the variance of the residuals (experimental pActivity minus predicted pActivity) across all data points in the split. This captures the spread of prediction errors in squared *log*_10_ units, complementing the correlation metrics which are invariant to scale and offset.

### Overtraining and generalization for simple models

Figure 11 is analogous to Figure 4 but for the two simple models (ligand-only and PCM). We see the same trend where the metrics for OOD splits tend to peak earlier than the ID splits. We also observe the lack of alignment between maximal regression performance and maximal classification performance.

**Figure 11:**
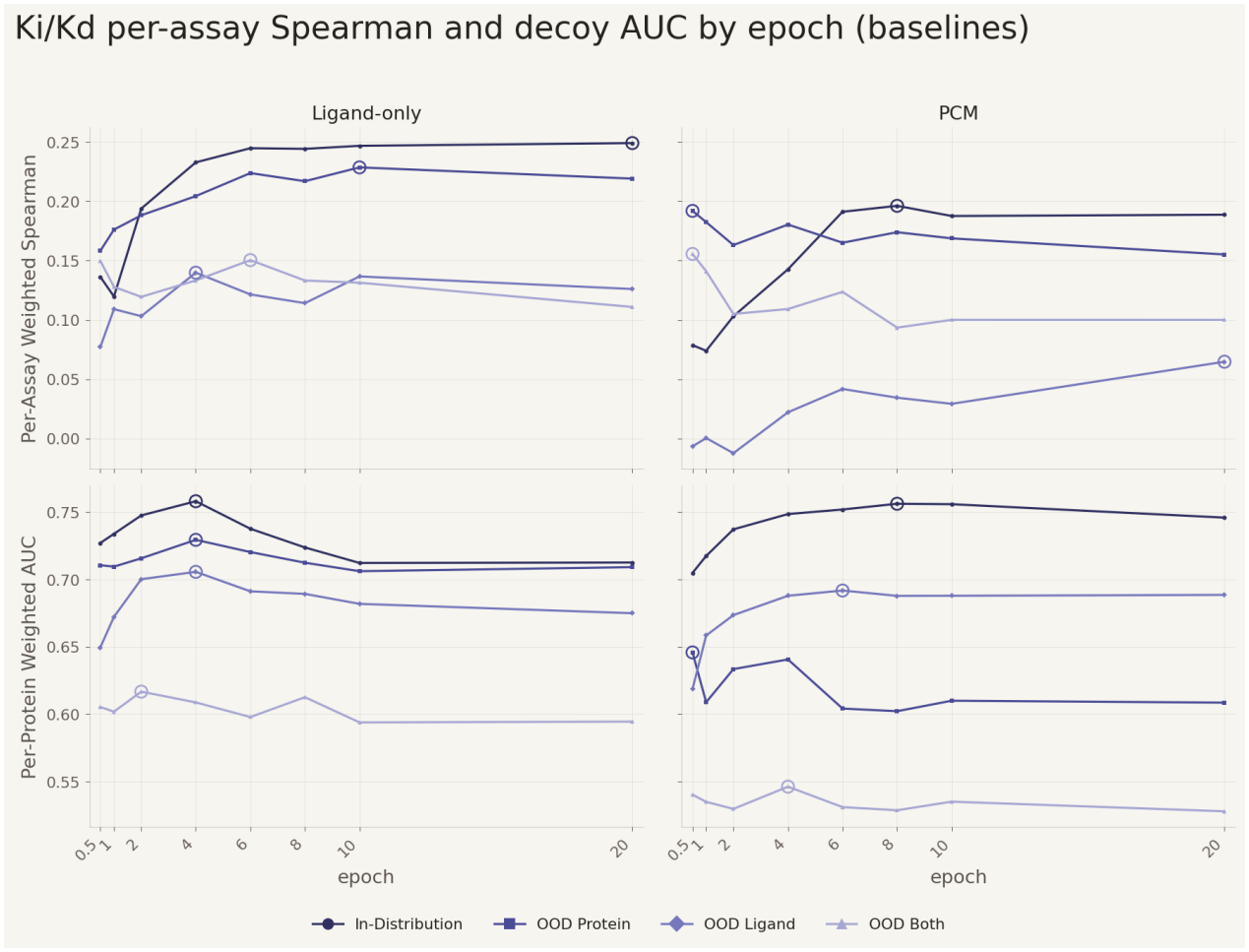
Analogous to Fig. 4 but for the simple models showing a trade-off also exists for these models.

### Performance over more discrete similarity bins

Here (Figures 13-12) we show a few extra plots related to Figure 5. Figure 12 shows the same plots in the main text but with two additional plots per model checkpoint. These have an x-axis with only the ligand similarity (rather than joint similarity) and the left plots are for proteins classified as ID, while the center plot is for proteins classified as OOD. Figure 13 shows the same data series as the figure from the main text, but without subtracting off the naive mean predictor model. Here we can see a clear downward trend which seems to indicate that performance improves as the similarity increases, but since the Δ*s* = 0 case also decreases, this really shows that high similarity systems tend to have low variance.

**Figure 12:**
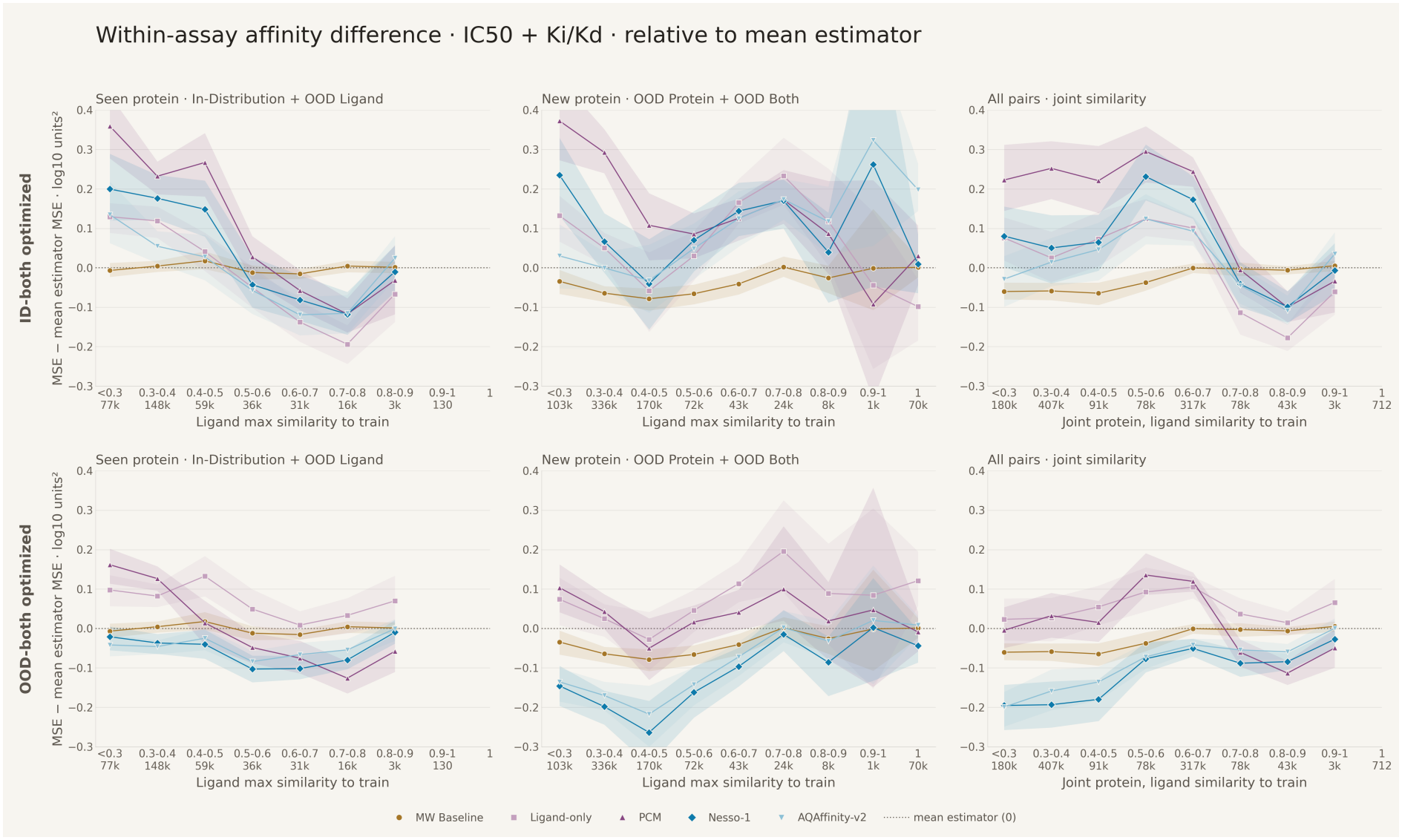
Additional look at performance degradation as a function of similarity. Here, we show the same y-axis as the main text figure, but we also include two extra plots that only inspect performance as a function of Tanimoto similarity for seen proteins (left) and unseen proteins (center).

**Figure 13:**
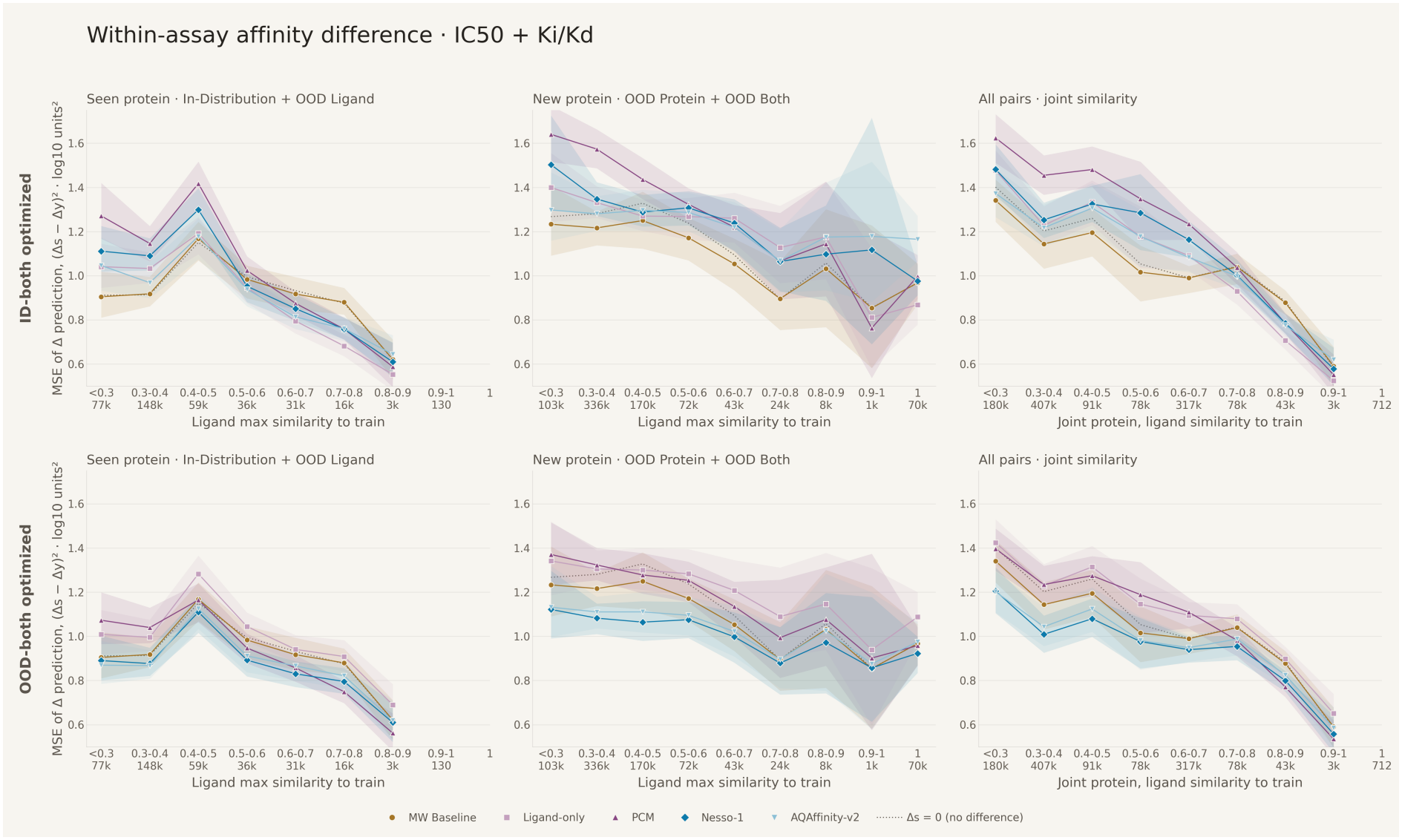
Additional look at performance degradation as a function of similarity. Here, we show the MSE without subtracting the mean estimator result. This reveals a downward trend but one that follows the mean estimator indicating this is driven by high-similarity results having low in-assay variance.

### Investigating alternative correlation metrics

The existing model comparisons use per-assay Spearman *ρ* (weighted mean across assays) to evaluate ranking quality on IC50 and KI/KD regression data. Spearman treats all pairwise comparisons equally, but in binding affinity prediction, correctly ranking two compounds with pActivity values of 5.01 vs 5.02 is far less meaningful than ranking 5.0 vs 8.0. Weighted Kendall’s *τ* variants can downweight or ignore pairs whose ground-truth difference is small, focusing evaluation on the ranking decisions that matter most. Here, we take a look at the impact of alternate correlation metrics on the ordering and conclusion of results.

## Methods

### General form

All variants share the weighted Kendall’s *τ* formula:

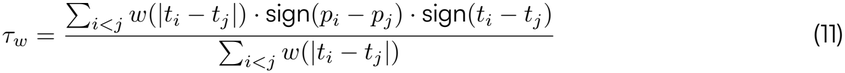

where *p* = predictions, *t* = target values, and *w* is a pair weight based on target difference *d* = |*t*_*i*_ − *t*_*j*_|.

#### Thresholded (epsilon-margin) Kendall’s *τ*

Pairs with target difference below *ε* are downweighted, suppressing noise from near-tied targets. Two ramp shapes were compared:

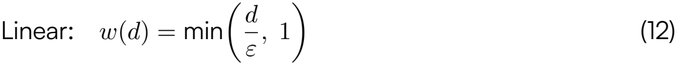

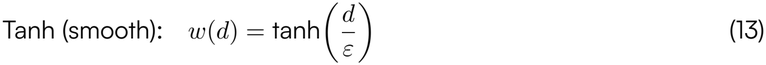

Epsilon values tested: 0.25, 0.5, 1.0, 1.5, 2.0 (pActivity units).

- *ε* = 0.25: suppresses pairs within ∼1.8-fold affinity difference
- *ε* = 0.5: roughly matches experimental noise (∼3-fold)
- *ε* = 1.0: suppresses pairs within ∼10-fold
- *ε* = 2.0: suppresses pairs within ∼100-fold

#### Difference-weighted Kendall’s *τ*

Weights each pair proportionally to target difference: *w*(*d*) = *d*. Large-difference pairs dominate the statistic.

#### Computation

For each variant, per-assay weighted *τ* was computed identically to the existing per-assay Spearman: group by assay ID, compute *τ* per assay (minimum 3 data points), then take the weighted mean across assays (weighted by assay sample size). Bootstrap 95% CIs use 1000 resamples of the assay-level records. This was applied to: 5 models (MW Baseline, Ligand-only, PCM, Nesso-1, AQAffinity-v2), the four validation splits (In-Distribution, OOD Protein, OOD Ligand, OOD Both), and the two measurement types (IC50, KI/KD).

## Results

### Linear and tanh ramps are negligibly different

At every *ε*, the two ramp shapes produce nearly identical results: mean absolute difference < 0.004, maximum < 0.006 across all model/split/measurement-type combinations. The ramp shape is irrelevant in practice. This can be observed in Figures 14 and 15 by comparing the magnitudes of the blue and red data series. For the comparable color depth, the magnitude of the bars are very similar.

**Figure 14:**
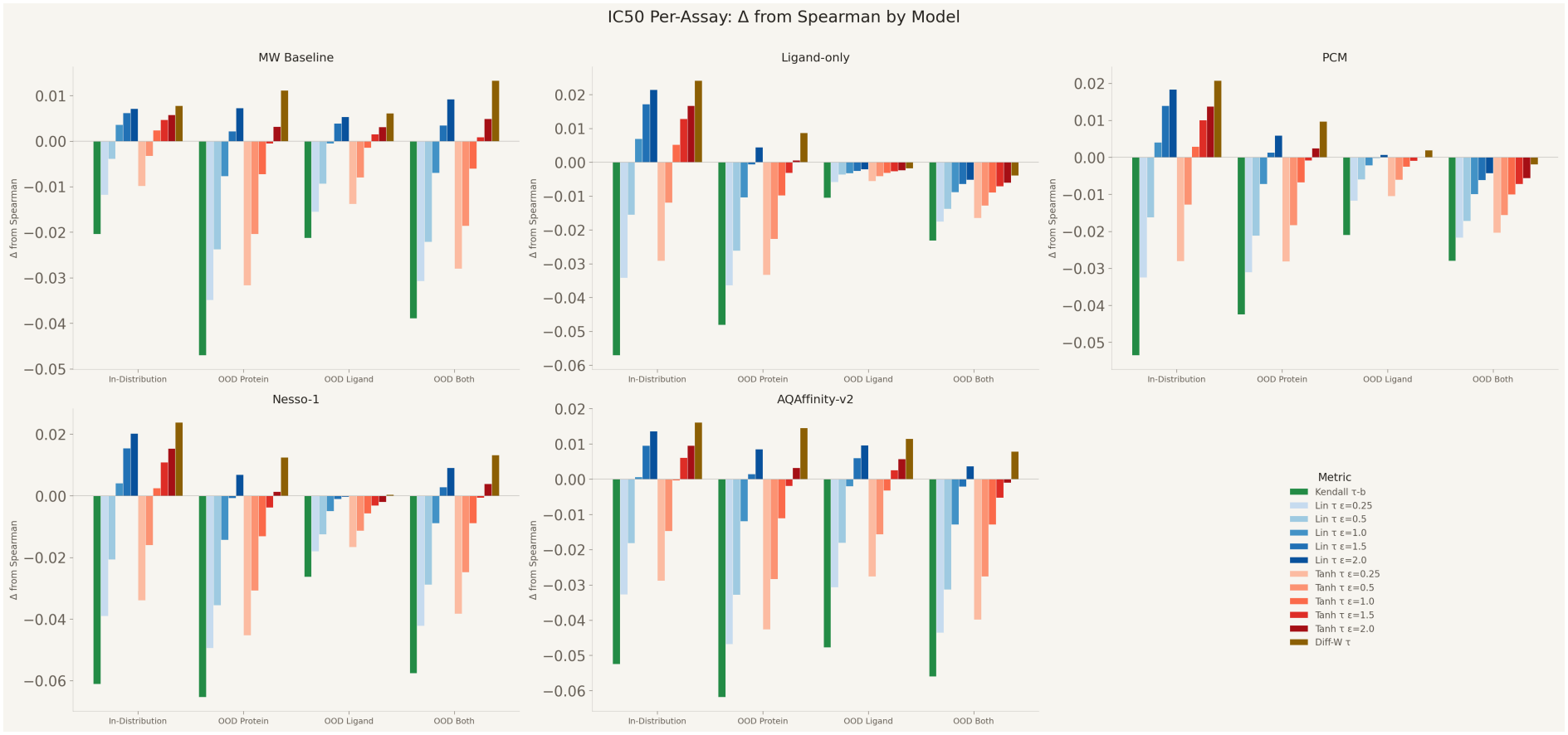
The difference between the weighted mean per-assay Spearman correlation and the variants studied here: unweighted, thresholded, and difference-weighted Kendall’s *τ* for IC50 assays.

**Figure 15:**
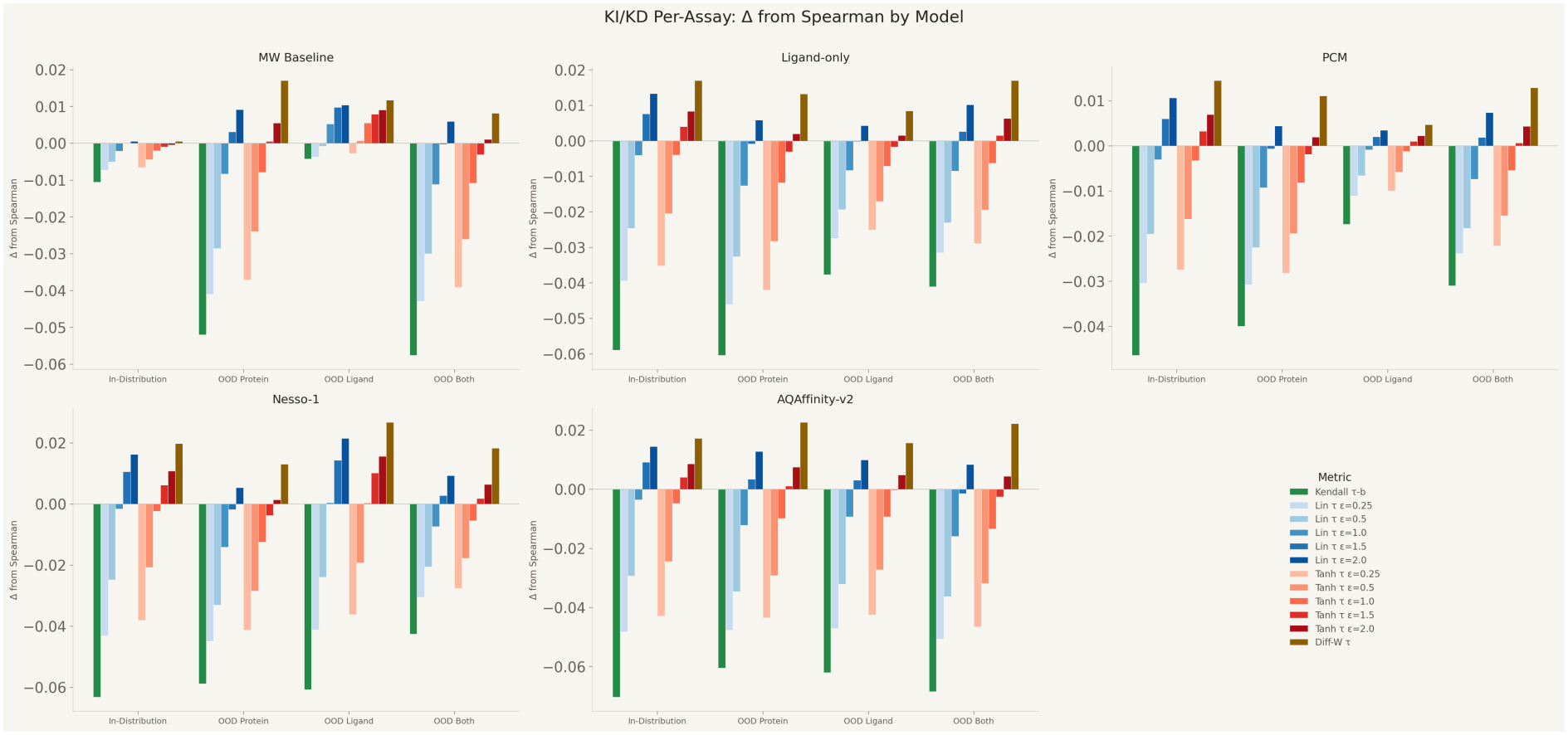
The difference between the weighted mean per-assay Spearman correlation and the variants studied here: unwighted, thresholded, and difference-weighted Kendall’s *τ* for *K*_*i*_/*K*_*d*_ assays.

### Weighted variants produce small, uniform shifts from Spearman

At *ε* = 0.5 (roughly matching experimental noise), the mean delta from Spearman is −0.019 for IC50 and −0.023 for KI/KD. These shifts are consistent across models and splits, so no model or split is disproportionately affected (see Figures 14-15).

### Most of the shift comes from switching correlation framework, not from pair weighting

Unweighted Kendall’s *τ*-b was included as a control to separate the effect of changing from Spearman to Kendall from the effect of pair weighting. *τ*-b consistently shows the largest negative delta from Spearman (mean −0.042 for IC50, −0.047 for KI/KD), confirming that the dominant factor is the inherent difference between the two frameworks. *τ* has a tighter effective range than *ρ*. The weighted variants actually recover toward Spearman relative to unweighted *τ*-b. This can be observed in Figures 14-15.

### Split ordering is nearly preserved

For IC50 across all five models, and for KI/KD across Ligand-only, PCM, Nesso-1, and AQAffinity-v2, every metric variant preserves the same split ordering as Spearman. The one exception is KI/KD MW Baseline, where *τ*-b and Diff-W *τ* swap OOD Protein and OOD Both (see Figure 16). The ordering in this case was within the bootstrapped 95% CI though, so this is not of consequence.

**Figure 16:**
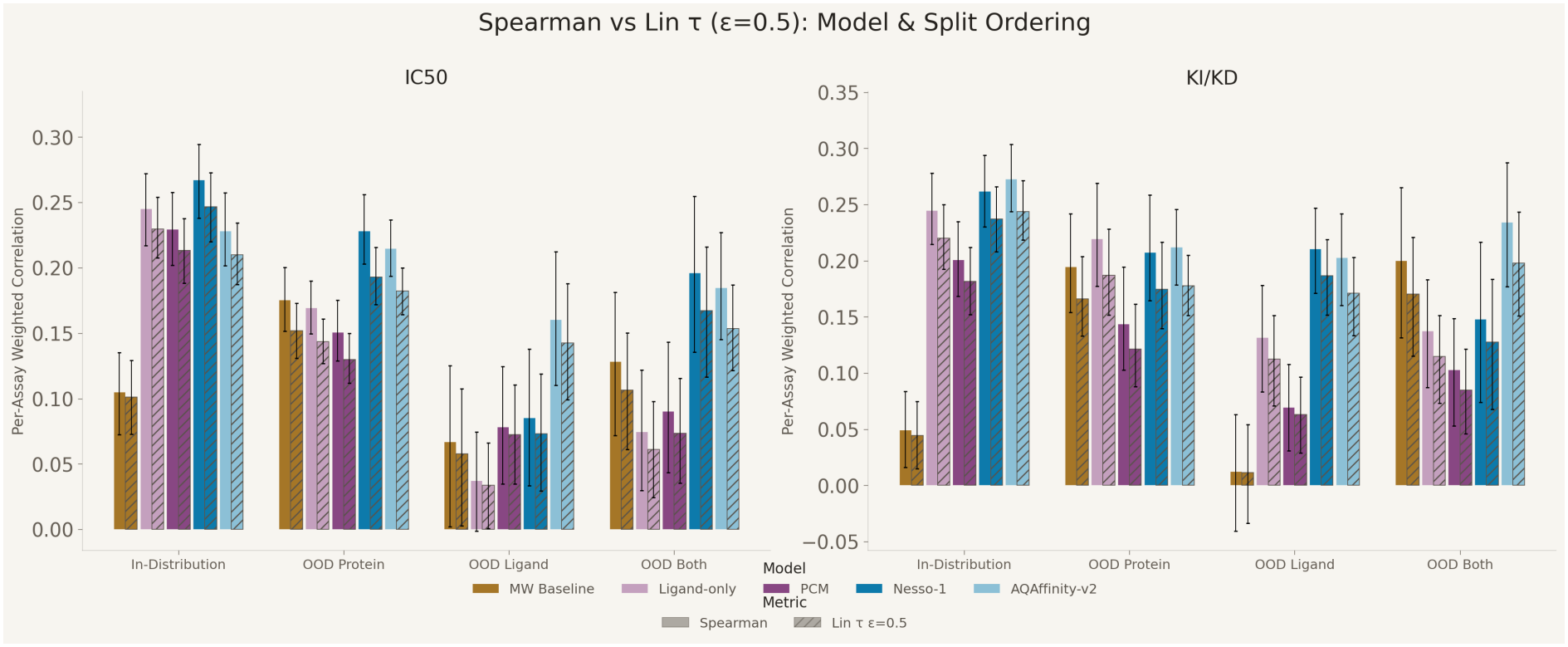
A comparison of the Spearman and Kendall correlations for *ε* = 0.5 to show a lack of difference in ordering.

### Model ordering is preserved

MW Baseline is the only model where In-Distribution underperforms some OOD splits (both IC50 and KI/KD), which is sensible since the notion of ID/OOD is not meaningful for this simple model. The relative model performance ordering holds under all metric variants, including Diff-W *τ* (Figure 17), which most aggressively upweights large-difference pairs and would most strongly correct for a low-variance bias. The performance trend across models holds (i.e. MW is the worst ID,IC50 and Nesso-1 is the best). There are small deviations but again these difference are small and within the bootstrapped CI. Large differences are maintained in the ordering.

**Figure 17:**
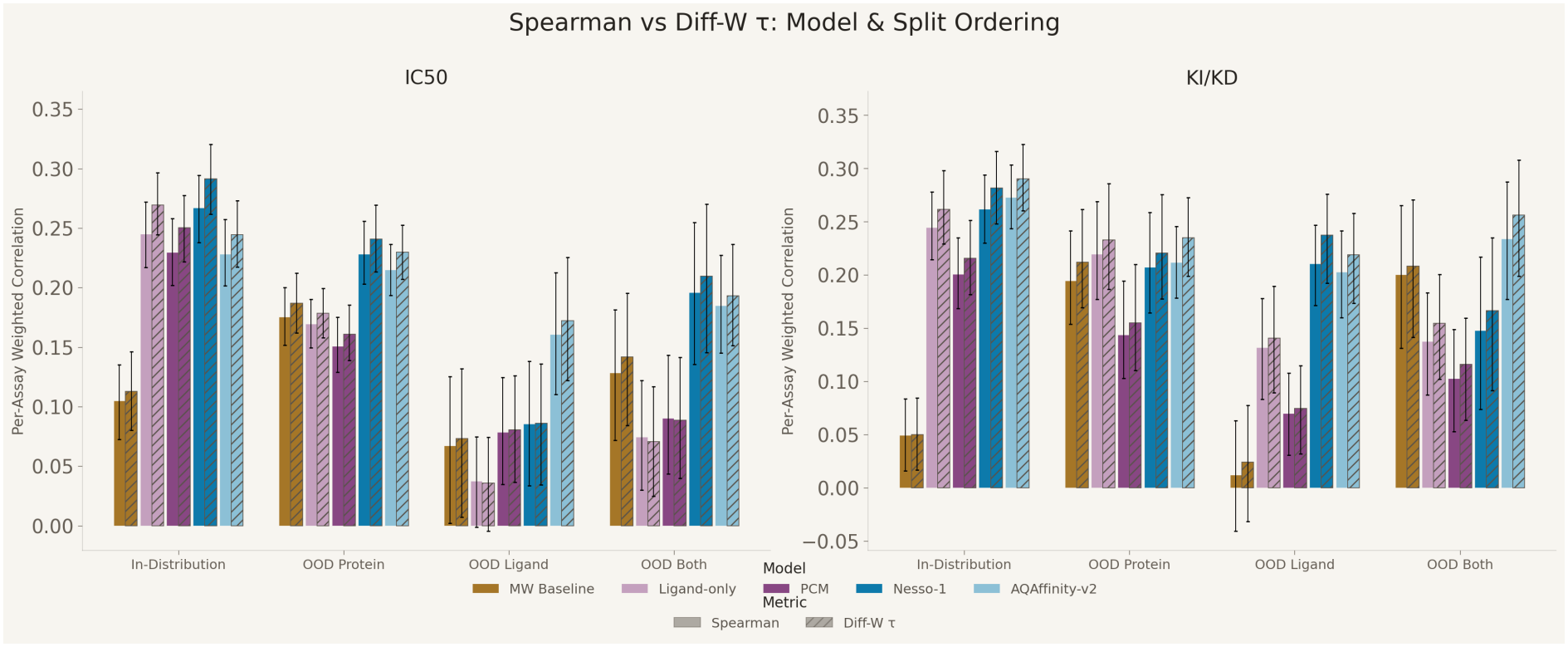
A comparison of the Spearman and difference-weighted Kendall correlations to show a lack of difference in ordering.

### Conclusions

Per-assay Spearman is not being meaningfully distorted by noisy low-variance assays in this dataset. A tolerance aware metric does not meaningfully change the conclusions provided in the main text over the regression task.

